# Information-guided neuronal sampling for efficient prediction of brain hemodynamics

**DOI:** 10.64898/2026.12.08.772120

**Authors:** Sabadnoor Singh, Mohammad S. E. Sendi

**Affiliations:** McLean Hospital, Belmont, MA, USA; Department of Psychiatry, Harvard Medical School, Boston, MA, USA; Department of Psychology, University of Massachusetts Amherst, Amherst, MA, USA

**Author notes:** **Corresponding authors:** Mohammad S. E. Sendi, Sabadnoor Singh.

## Abstract

Advances in neural recording technologies have substantially increased measurement capacity, yet identifying the most informative neurons for a specific biological objective remains unresolved. Here, we introduce an information-guided neuronal sampling framework integrating active learning with simultaneous single-cell calcium imaging and brain-wide functional magnetic resonance imaging in awake mice. Under random time-point-based validation, strategically selected subsets of 20 neurons recovered approximately 97% of full-population predictive performance for local blood-oxygen-level-dependent fluctuations, compared with 63% for random selection. Model-driven strategies outperformed diversity-driven approaches, highlighting the value of prioritizing target-specific predictive information over neuronal diversity alone. Under more stringent held-out-trial validation, these advantages were animal-dependent. Exploratory analyses in two of five mice showed that expected model change recovered 90% of full-population predictive performance using 12 and 14 neurons, compared with 27 and 28 neurons under random sampling, respectively. Our findings establish a computational foundation for information-efficient neural recording and motivate adaptive experimental systems that prioritize the predictive utility, rather than simply the quantity, of neuronal measurements.

## Introduction

Advances in neural recording technologies have expanded the scale at which brain activity can be measured, from individual neurons to distributed brain systems^1,2^. However, increasing measurement capacity does not necessarily yield a proportional increase in information about a target biological signal. Neuronal populations exhibit structured collective dynamics, shared variability, and information redundancy^3–6^, suggesting that an individual neuron’s informativeness depends not only on its relationship to the target signal but also on the information already captured by other neurons. The challenge, therefore, is not simply to maximize the number of recorded neurons, but to determine which neurons to prioritize for measurement and how many are needed to achieve a desired level of predictive performance. Addressing this challenge could establish a computational foundation for information-efficient neuronal data acquisition and experimental design.

Simultaneous optical imaging and functional magnetic resonance imaging (fMRI) enables investigation of this question across spatial scales. Blood-oxygen-level-dependent (BOLD) fMRI measures brain-wide hemodynamic fluctuations associated with neuronal activity^7^, whereas calcium imaging resolves activity at the level of individual neurons^8^. Previous studies combining optical recordings with hemodynamic imaging have established relationships between local population activity and macroscale brain dynamics^9–14^. However, population-level optical measurements obscure the individual and complementary contributions of neurons to hemodynamic fluctuations. Recent technological advances have enabled simultaneous single-cell calcium imaging and brain-wide BOLD fMRI in awake mice^15^. Using this approach, Ubaghs et al. demonstrated that individual neuron activity in the barrel cortex predicts local BOLD fluctuations. Whether this predictive information requires extensive sampling of the neuronal population or can be recovered from a compact, strategically selected subset remains unknown.

Active learning provides a computational framework for improving measurement efficiency by sequentially prioritizing observations according to their expected contribution to a predictive model^16–18^. In neuroscience, adaptive experimental strategies have been used to identify informative stimuli, optimize experimental conditions and personalize brain stimulation parameters^19–22^. A complementary, less explored challenge is determining which biological units to prioritize for measurement rather than which experimental conditions to investigate. Selecting neurons solely according to their individual association with a target signal may prioritize redundant measurements, whereas selecting neurons based on activity diversity may capture variation unrelated to the target. Active-learning strategies, such as expected model change^17^, offer an alternative by prioritizing candidate measurements according to their anticipated influence on an existing predictive model. Whether adapting these strategies to neuronal selection can reduce the number of neuronal measurements required to achieve a desired level of predictive performance across independent experimental observations remains unresolved.

Here, we introduce an information-guided neuronal sampling framework to identify which neurons to prioritize for measurement and how many are needed to achieve a desired level of predictive performance. By integrating active-learning principles with multiscale neuroimaging, our framework shifts the emphasis from maximizing the number of neuronal measurements to maximizing their predictive utility. Using simultaneous single-cell calcium imaging and brain-wide BOLD fMRI recordings from awake mice^15^, we systematically evaluate neuronal selection strategies based on individual relevance, activity diversity and incremental contributions to predictive models. Under random time-point-based validation, 20 strategically selected neurons recover approximately 97% of full-population predictive performance, compared with 63% for random selection. Under more stringent held-out-trial validation, the benefits of strategic selection are animal-dependent. Exploratory analyses in two of five mice show that expected model change recovers 90% of full-population predictive performance using only 12 and 14 neurons, respectively, compared with 27 and 28 neurons under random sampling. Together, these findings demonstrate the potential of information-guided neuronal selection to substantially reduce neuronal measurement requirements and establish a computational foundation for adaptive, information-efficient experimental design in multiscale neuroscience.

## Results

### Predictive performance depends on the number and composition of sampled neurons

To investigate neuronal sampling efficiency across spatial scales, we leveraged simultaneous single-cell calcium imaging and brain-wide BOLD fMRI recordings from five awake mice^1^□. The dataset comprised 236 layer 2/3 barrel-cortex neurons (33–70 per animal) recorded during 12 whisker stimulation trials per mouse (**Supplementary Table 2**). We formulated neuronal sampling as a predictive feature-selection problem, with individual neuronal calcium time series serving as candidate features and BOLD fluctuations as prediction targets (**Fig. 1a**). Using linear support vector regression and random tenfold cross-validation across time points, models incorporating all recorded neurons predicted BOLD fluctuations in the stimulus-activated barrel cortex with approximately 4–12-fold lower normalized root mean squared error (NRMSE) than temporally shuffled neuronal activity (1,000 repetitions; *p* = 0.001 in every mouse), with R^2^ ranging from 0.07 to 0.63 across mice (**Fig. 1b; Supplementary Table 2**). Predictive performance increased with neuronal subset size, reaching mean R^2^ values of 0.13, 0.22 and 0.27 with 10, 20 and 30 randomly selected neurons, respectively. These subsets recovered approximately 37%, 63% and 77% of full-population predictive performance (R^2^ = 0.35), without reaching a clear performance plateau (**Fig. 1c**).

**Fig. 1.**
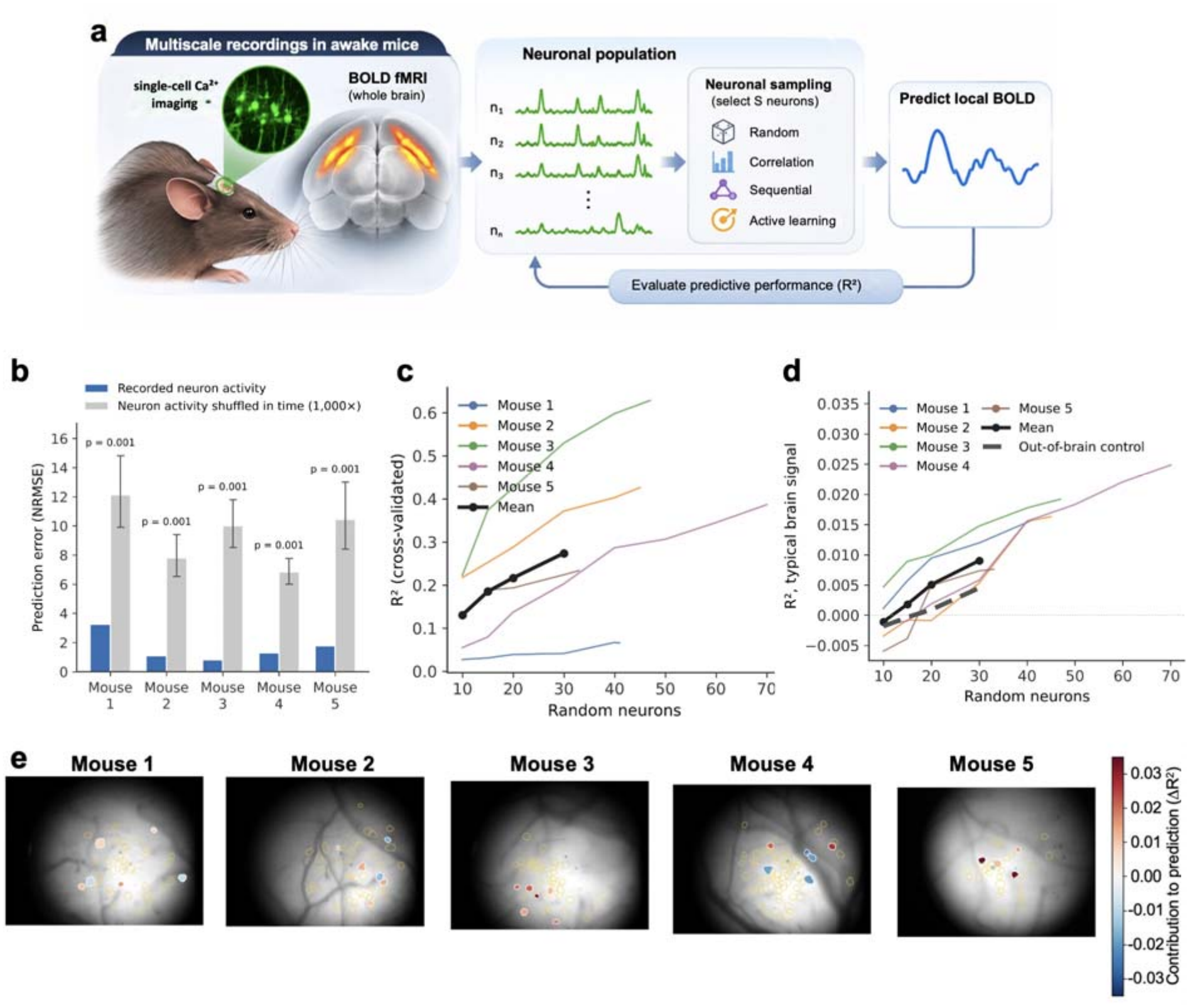
Experimental framework and baseline characterization of neuronal sampling efficiency. **a)** Overview of the neuronal sampling framework integrating simultaneous single-cell calcium imaging and brain-wide BOLD fMRI to evaluate neuronal selection strategies for local BOLD prediction. The AI-generated illustrations (ChatGPT, OpenAI) are schematic representations and do not depict actual experimental recordings. **b)** Prediction error (NRMSE) using recorded neuronal activity (blue) and temporally shuffled activity (gray; 1,000 repetitions; *p* = 0.001 in every mouse). **c)** Cross-validated predictive performance (R^2^) for the activated barrel cortex as a function of randomly sampled neurons. Colored lines represent individual mice; the black line represents the group mean. **d)** Corresponding predictive performance across the remaining 21 brain signals; the thick dashed line shows the out-of-brain control. **e)** Spatial maps of individual neuronal contributions (ΔR^2^) to local BOLD prediction. Neuronal footprints are overlaid on each mouse’s average field-of-view image obtained from the original dataset published by Ubaghs et al.^1^□. The six neurons with the largest contributions are filled, with red and blue representing positive and negative regression weights, respectively, and all other neurons are outlined. Analyses included 236 neurons across five mice.

Across the remaining 21 brain signals, predictive performance was substantially lower, with a median R^2^ of 0.017 using all recorded neurons (**Fig. 1d**). The out-of-brain control exhibited comparable predictive performance to several brain regions (median R^2^ = 0.012), suggesting that shared signal fluctuations may contribute to apparent nonlocal predictive information. Mapping individual neuronal contributions onto their spatial footprints revealed substantial heterogeneity in predictive contributions, with highly informative neurons interspersed among neurons with smaller contributions and both positively and negatively weighted neurons present within individual fields of view, although in mouse 3 all six top-contributing neurons were positively weighted (Fig. 1e). Together, these findings motivate neuronal selection strategies that prioritize predictive utility rather than measurement quantity alone.

### Informed neuronal selection improves local BOLD prediction with fewer neurons

The gradual increase in predictive performance with randomly sampled neurons motivated us to investigate whether informed neuronal selection could recover full-population performance with fewer measurements. We compared random selection, correlation-based selection and residual-based forward stepwise selection (see Methods). Whereas correlation-based selection prioritizes individual neuronal–BOLD associations, forward stepwise selection identifies complementary information beyond that captured by previously selected neurons. All strategies began with identical sets of five randomly selected neurons, with subsequent selection restricted to training folds.

To evaluate the benefits of informed selection, we examined predictive performance across neuronal subset sizes. Both informed strategies outperformed random selection in all five mice at each evaluated subset size (10, 15, 20 and 30 neurons; **Fig. 2a**). With 10 neurons, correlation-based and forward stepwise selection achieved mean R^2^ values of 0.26 and 0.28, respectively, compared with 0.13 for random selection. At 20 neurons, these values increased to 0.30 and 0.34, compared with 0.22 for random selection.

**Fig. 2.**
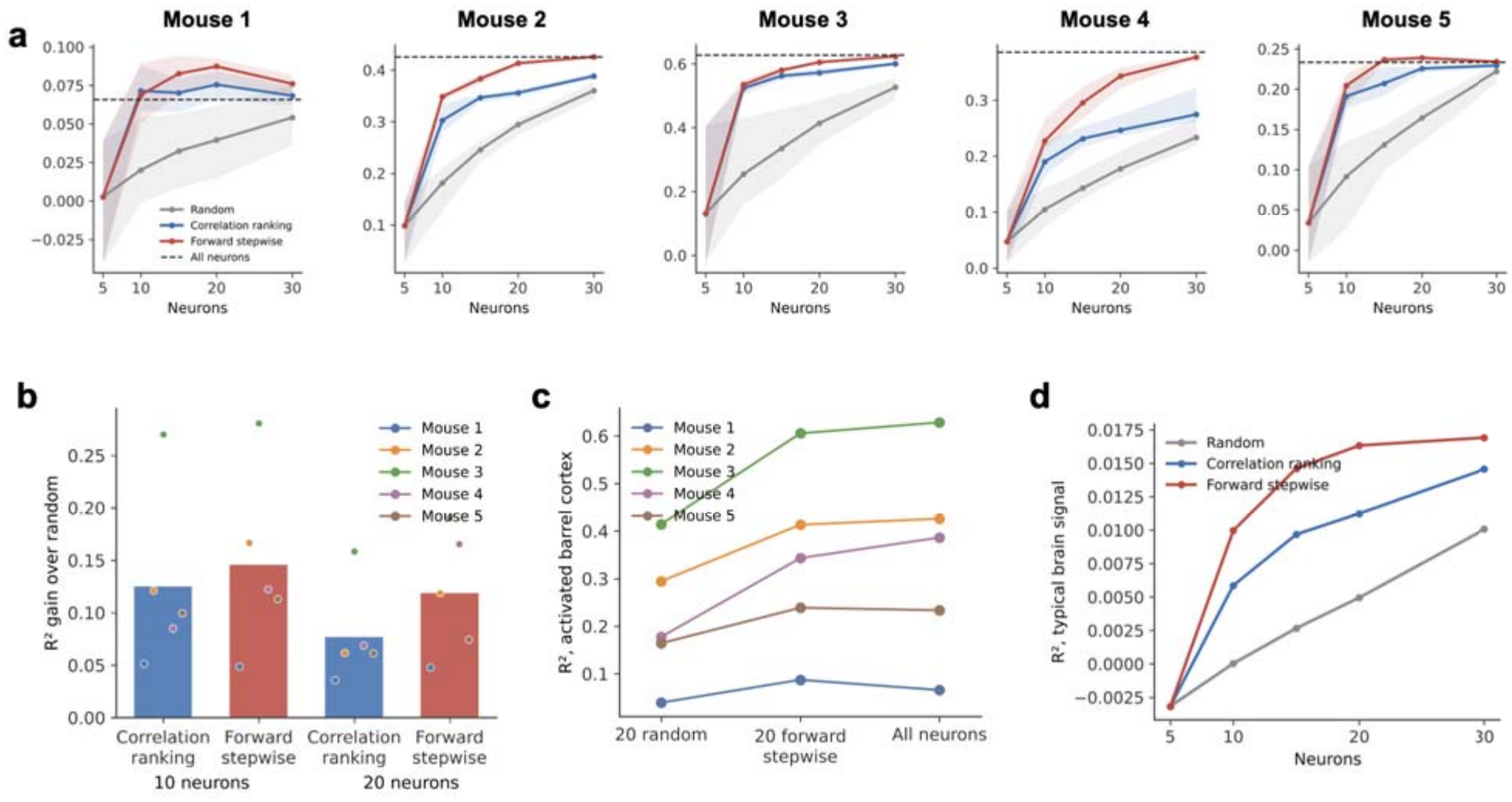
Informed neuronal selection recovers near-full-population predictive performance with approximately 20 neurons. **a)** Cross-validated local BOLD predictive performance (R^2^) as a function of neuronal subset size for random selection, correlation ranking and forward stepwise selection across five mice. Dashed lines indicate full-population performance. **b)** Improvement in R^2^ relative to random selection at subset sizes of 10 and 20 neurons. Bars represent group means, and dots represent individual mice. **c)** Predictive performance using 20 randomly selected neurons, 20 forward-selected neurons and the full recorded neuronal population. **d)** Predictive performance across the remaining 22 BOLD signals as a function of neuronal subset size.

We quantified these improvements using two-sided paired *t*-tests across the five mice and applied Benjamini–Hochberg FDR correction across the eight comparisons. Both strategies significantly outperformed random selection at 10 neurons (correlation-based: ΔR^2^ = 0.126, *q* = 0.040; forward stepwise: ΔR^2^ = 0.146, *q* = 0.040) and 20 neurons (correlation-based: ΔR^2^ = 0.077, *q* = 0.040; forward stepwise: ΔR^2^ = 0.120, *q* = 0.040). Improvements were also significant at 15 and 30 neurons (*q* = 0.040 and 0.049, respectively, for both strategies; **Fig. 2b; Supplementary Table 3**).

We next assessed how efficiently informed selection recovered full-population predictive performance. With only 20 neurons, forward stepwise selection recovered approximately 97% of mean full-population performance (R^2^ = 0.34 versus 0.35, *p* = 0.41), compared with 63% for random selection (**Fig. 2c**). Forward stepwise selection also outperformed correlation-based selection in all five mice at this subset size, although the difference was not statistically significant (ΔR^2^ = 0.04, *p* = 0.056).

Finally, we examined whether these benefits extended beyond the local recording region. Although forward stepwise selection improved prediction across the remaining 22 fMRI signals (ΔR^2^ = 0.011 at 20 neurons, *p* = 0.006), median R^2^ remained below 0.025 in every mouse (**Fig. 2d**). Together, these findings highlight the benefits of complementary neuronal information for efficient local BOLD prediction under time-point-based validation.

### Model-driven active learning improves neuronal sampling efficiency

We next evaluated two model-driven active-learning strategies, query by committee (QBC)^23^ and expected model change (EMC)^17^, and two diversity-driven strategies, greedy sampling (GS)^16^ and representative and diverse sampling (RD), against random sampling. Each strategy began with five randomly selected neurons, with subsequent selection restricted to training data and performance evaluated on held-out time points across 20 repetitions per mouse.

Both model-driven strategies outperformed random sampling across all five mice at each evaluated subset size (**Fig. 3a**). With 10 neurons, EMC and QBC achieved mean R^2^ values of 0.27 and 0.25, respectively, compared with 0.13 for random sampling. At 20 neurons, EMC and QBC achieved R^2^ values of 0.33 and 0.30, respectively, compared with 0.22 for random sampling. To quantify these improvements, we performed two-sided paired t-tests across the five mice and applied Benjamini–Hochberg FDR correction across the 16 comparisons, comprising four active-learning strategies and four subset sizes. EMC significantly outperformed random sampling at 10, 15 and 20 neurons (ΔR^2^ = 0.140, 0.130 and 0.116, respectively; all q = 0.049), as did QBC at 15 and 20 neurons (ΔR^2^ = 0.102 and 0.087, respectively; both q = 0.049; **Fig. 3b**; Supplementary Table 4). EMC recovered approximately 97% of mean full-population predictive performance (R^2^ = 0.33 versus 0.34) with 20 neurons and yielded a lower area under the prediction-error curve than random sampling across all 100 runs.

**Fig. 3.**
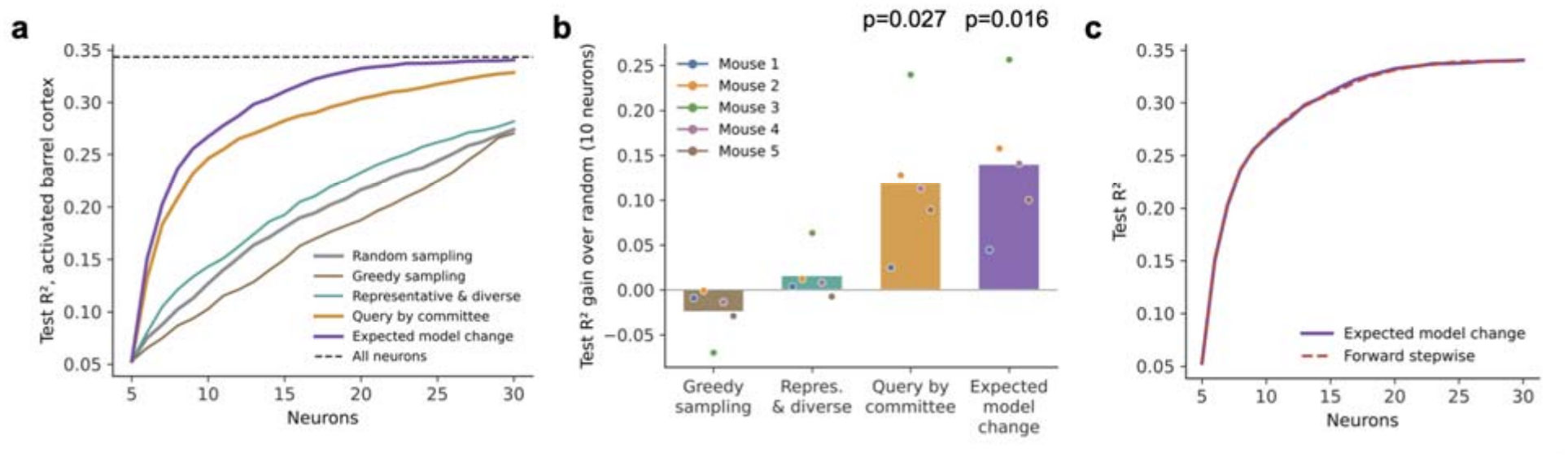
Model-driven active learning improves neuronal sampling efficiency. **a)** Local BOLD predictive performance (test R^2^) as a function of neuronal subset size for four active-learning strategies and random sampling. The dashed line indicates full-population performance. **b)** Improvement in predictive performance relative to random sampling at 10 neurons. Bars represent group means, and dots represent individual mice. **c)** Comparison of expected model change and forward stepwise selection under identical training and test partitions. Performance was evaluated across 20 repetitions per mouse (n = 5 mice).

In contrast, diversity-driven strategies provided no significant improvement over random sampling. GS significantly underperformed random sampling at 15 neurons (ΔR^2^ = −0.031, q = 0.049) and 20 neurons (ΔR^2^ = −0.029, q = 0.016), whereas RD yielded comparable predictive performance to random sampling across all evaluated subset sizes (all q ≥ 0.057; **Supplementary Table 4**). Furthermore, EMC and forward stepwise selection exhibited nearly identical learning curves under identical training and test partitions (**Fig. 3c**). Together, these findings highlight the importance of target-specific predictive information, rather than neuronal diversity alone, in identifying informative neuronal subsets

### Neuron-specific predictive information persists across held-out trials in a subset of mice

To assess predictive generalizability beyond temporally dependent observations, we implemented a more stringent evaluation framework using directly acquired BOLD measurements, hemodynamic response function-convolved calcium activity and ridge regression with leave-one-trial-out cross-validation. Full-population predictive performance decreased in all five mice, with R^2^ ranging from −0.09 to 0.19, compared with 0.07 to 0.63 under the original evaluation^15^. Mice 3 and 5 retained positive predictive performance (R^2^ = 0.19 in both animals), whereas performance approached or fell below zero in the remaining mice (**Fig. 4a; Supplementary Table 5**).

**Fig. 4.**
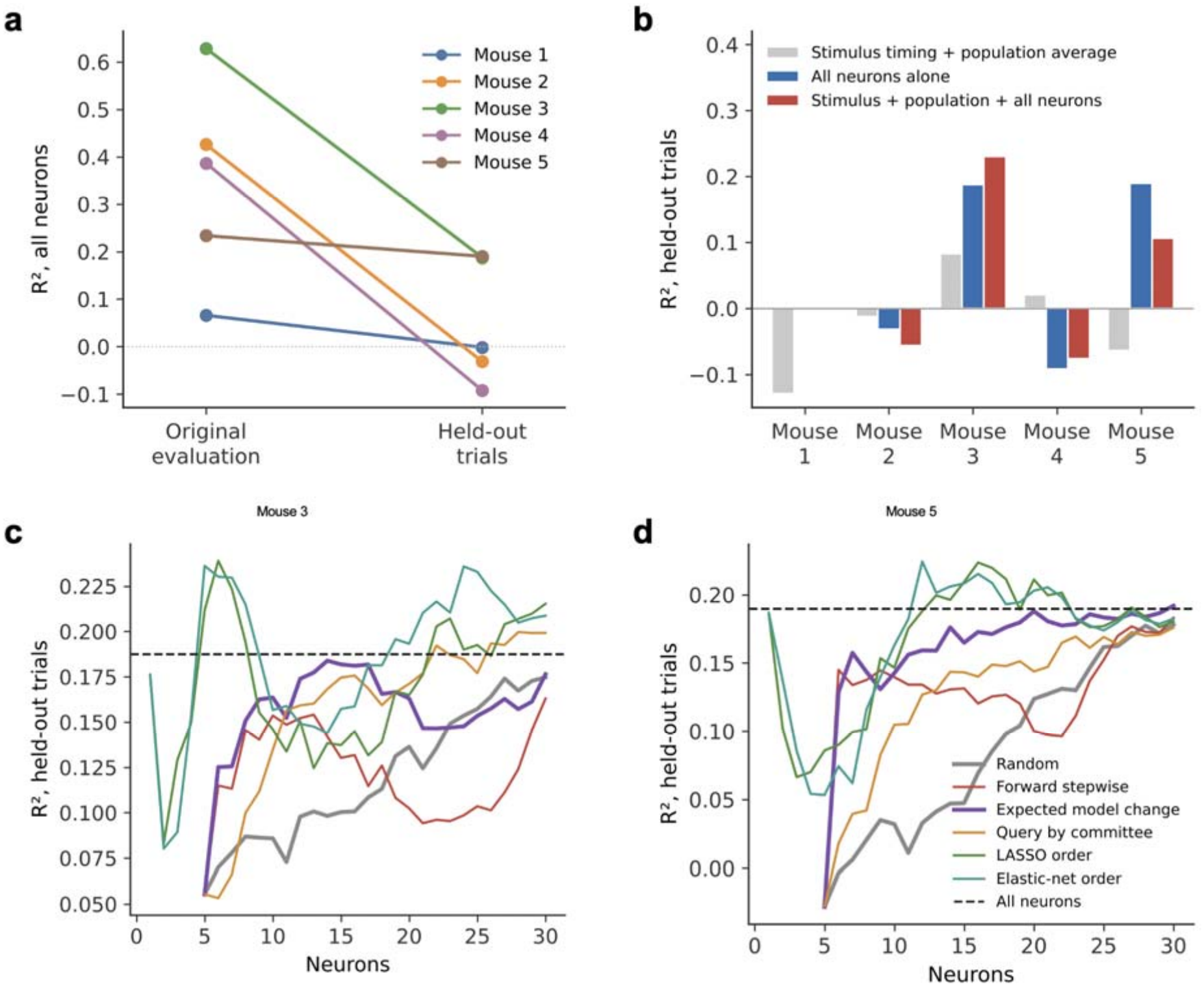
Neuron-specific predictive information across held-out experimental trials. **a)** Full-population predictive performance (R^2^) under the original time-point-based and held-out-trial evaluation frameworks across five mice. **b)** Predictive performance of models incorporating stimulus timing and population-average activity, individual neuronal activity, or their combination. **c**,**d**, Predictive performance as a function of neuronal subset size across selection strategies in mice 3 and 5, respectively. Dashed lines indicate full-population predictive performance.

To isolate neuron-specific predictive information beyond stimulus-related and population-average activity, we compared models incorporating stimulus timing and population-average calcium activity, individual neuronal activity, or their combination. Adding individual neuronal activity to the reference model improved predictive performance in mice 3 and 5 (ΔR^2^ = 0.15 and 0.17, respectively; trial-swap permutation tests, 1,000 permutations, *p* = 0.042 and *p* = 0.003, respectively; **Fig. 4b**). After FDR correction across the five animals for this prespecified primary target, the improvement remained significant in mouse 5 (*q* = 0.015) but not in mouse 3 (*q* = 0.10). Mouse 1 did not reach nominal significance (ΔR^2^ = 0.13, *p* = 0.061), and its predictive performance remained close to zero. Across all 23 BOLD signals, 13 of 115 mouse–signal combinations reached nominal significance (*p* < 0.05), compared with approximately six expected by chance, and none survived FDR correction across the 115 combinations (minimum *q* = 0.17). Although no selection strategy significantly outperformed random sampling across all five mice after multiple-comparison correction, informed selection improved sampling efficiency in mice 3 and 5. LASSO- and elastic-net-based selection occasionally exceeded full-population predictive performance, illustrating the potential benefits of selecting compact neuronal subsets (**Fig. 4c,d; Supplementary Table 6**).

In mouse 3, EMC recovered 80%, 90% and 95% of full-population predictive performance using 8, 12 and 14 neurons, respectively, whereas random sampling required 24 and 27 neurons to recover 80% and 90% (**Fig. 4c**). In mouse 5, EMC achieved these thresholds using 7, 14 and 20 neurons, respectively, compared with 25 and 28 neurons for random sampling to recover 80% and 90% (**Fig. 4d**). Random sampling did not recover 95% of full-population performance within the evaluated sampling range in either mouse (**Supplementary Table 7**). These findings provide exploratory evidence that informed neuronal selection can substantially reduce neuronal measurement requirements for local BOLD prediction across unseen trials in animals exhibiting generalizable neuron-specific predictive information.

### BOLD-relevant information is distributed across complementary patterns of neuronal activity

To characterize informative neurons, we examined 14 properties spanning stimulus responsiveness, calcium dynamics, spatial location, neuronal redundancy and network topology. Neuronal–BOLD coupling strength was the only property nominally associated with selection frequency (mean Spearman ρ = 0.27, *p* = 0.01), although this association did not survive FDR correction across the 14 properties (*q* = 0.13). Network centrality was not significantly associated with selection frequency (eigenvector centrality: ρ = −0.06, *p* = 0.57; strength: ρ = −0.06, *p* = 0.63; **Supplementary Table 8**), and the ten most frequently selected neurons collectively spanned all identified neuronal communities in four of five mice (two of four communities in mouse 5).

In mice 3 and 5, population-average calcium activity yielded negative held-out-trial R^2^ values. Although ten hub neurons outperformed ten peripheral neurons, their predictive performance was comparable to that of ten randomly selected neurons. Furthermore, ten components derived from principal component analysis (PCA), independent component analysis (ICA) or non-negative matrix factorization (NMF) recovered substantial proportions of full-population predictive performance (**Fig. 5a; Supplementary Table 9**). These findings suggest that structured patterns of neuronal co-activity capture BOLD-relevant information more effectively than population averaging.

**Fig. 5.**
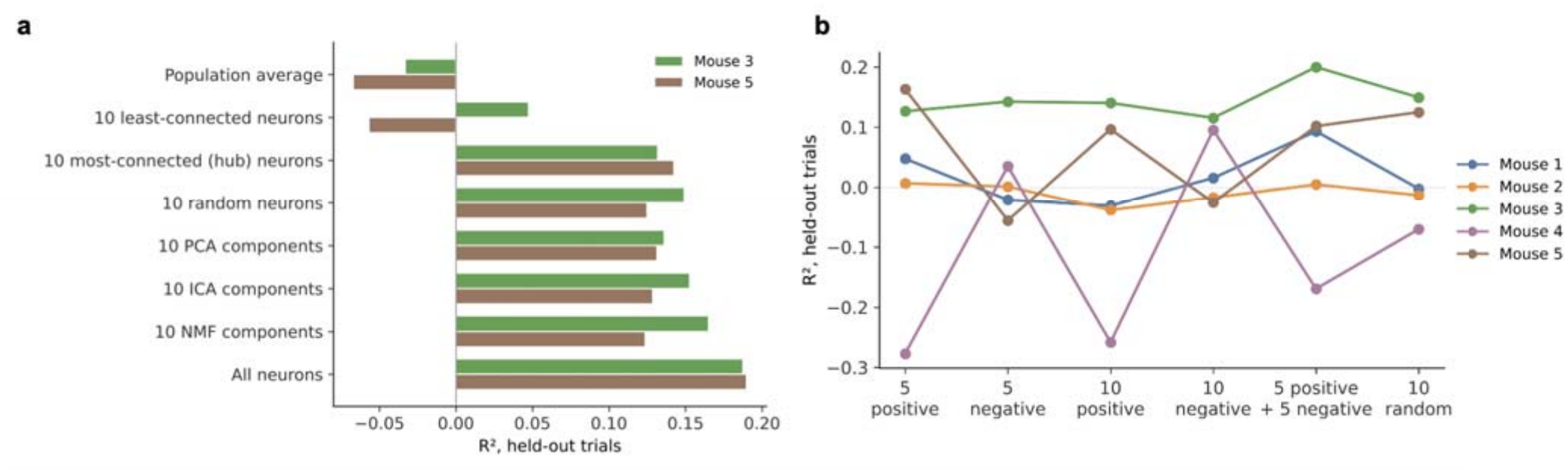
Functional organization of BOLD-relevant neuronal information. **a)** Held-out-trial predictive performance (R^2^) of population-average activity, peripheral, hub and randomly selected neurons, low-dimensional representations derived from PCA, ICA and NMF, and the full neuronal population in mice 3 and 5. **b)** Predictive performance of subsets comprising five or ten positively or negatively BOLD-coupled neurons, a balanced combination of five positively and five negatively coupled neurons, and ten randomly selected neurons across five mice. Colored lines represent individual mice.

We further examined the complementary contributions of positively and negatively BOLD-coupled neurons, which exhibited increased and suppressed stimulus-related calcium activity, respectively (mean stimulus-response t-statistics of 2.2 and −1.1). Comparing subsets of five or ten positively or negatively coupled neurons, ten randomly selected neurons and a balanced combination of five positively and five negatively coupled neurons revealed substantial inter-animal variability (**Fig. 5b; Supplementary Table 9**). The balanced subset achieved the highest predictive performance in mice 1 and 3 (R^2^ ≈ 0.09 and 0.20, respectively), outperforming equally sized subsets containing exclusively positively or negatively coupled neurons. However, this advantage was not consistently observed across the remaining animals. Together, these findings suggest that BOLD-relevant information resides in heterogeneous patterns of neuronal activity and that the predictive benefits of combining functionally distinct neurons vary across animals.

## Discussion

Advances in neural recording technologies have substantially expanded our ability to investigate brain activity across spatial scales^1,2^. However, designing experimental systems that efficiently capture biologically relevant information remains a fundamental challenge. Here, we introduce an information-guided neuronal sampling framework that shifts the emphasis from maximizing neuronal measurement capacity to optimizing predictive utility. By integrating active-learning principles with simultaneous single-cell calcium imaging and brain-wide BOLD fMRI, we demonstrate that strategically selected neuronal subsets can recover substantial predictive performance using considerably fewer neurons than random sampling. Importantly, exploratory analyses revealed that these advantages could persist across held-out experimental trials in a subset of animals, providing a computational foundation for information-efficient neural recording and adaptive experimental design.

A central finding of this study is that neuronal sampling efficiency depends on the relevance and complementary contributions of neuronal measurements, not their number alone. Under time-point-based validation, 20 neurons selected using residual-based forward stepwise selection recovered approximately 97% of full-population predictive performance, compared with 63% for randomly selected neurons. This observation is consistent with the structured organization, shared variability and informational redundancy of neuronal populations^3–6,24,25^. Furthermore, model-driven active-learning strategies improved sampling efficiency, whereas diversity-driven strategies provided limited or no improvement over random sampling. The comparable performance of expected model change and forward stepwise selection suggests that prioritizing information not adequately captured by existing measurements is a key principle underlying efficient neuronal selection. These findings highlight the importance of considering neuronal informativeness as a target-dependent property that emerges from both individual relevance and collective predictive contributions.

The ability to recover substantial predictive performance from compact neuronal subsets has important implications for designing future neural recording systems. Although technological advances have substantially increased neuronal measurement capacity^1,2,26,27^, information-guided sampling offers a complementary approach by allocating finite experimental resources according to the predictive utility of individual measurements^16–18^. Depending on the acquisition architecture, this approach could reduce hardware complexity, computational demands, data transmission requirements and optical exposure^26,28,29^, while enabling higher temporal resolution, longer recording durations or broader anatomical coverage^30,31^. Importantly, reducing neuronal measurement requirements for a specific predictive objective does not necessarily imply reducing overall recording capacity; instead, it creates opportunities to reallocate resources toward additional biological targets and experimental objectives. Our framework therefore provides a computational foundation for designing future recording systems that jointly optimize neuronal identity, measurement quantity, acquisition cost and predictive performance.

The held-out-trial analyses provide exploratory proof-of-concept evidence that this approach is feasible across unseen experimental observations. In two animals showing evidence of neuron-specific predictive information, although only one remained statistically significant after FDR correction, the expected model change recovered 90% of full-population predictive performance using only 12 and 14 neurons, compared with 27 and 28 neurons under random sampling, respectively. Moreover, subsets identified through LASSO and elastic-net regularization occasionally exceeded full-population predictive performance, suggesting that excluding less informative or redundant neuronal predictors may improve generalization. These findings indicate that information-efficient neuronal selection is not restricted to a single computational strategy. Although no selection strategy significantly outperformed random sampling across all five animals after correction for multiple comparisons, these findings illustrate the potential to reduce neuronal measurement requirements by approximately half in animals exhibiting generalizable neuron-specific predictive information. Future adaptive recording systems could therefore incorporate assessments of predictive reliability alongside neuronal selection, allowing acquisition decisions to account for both the informativeness of individual neurons and the stability of their relationships with the biological target.

Beyond experimental efficiency, our findings provide insights into the functional organization of BOLD-relevant neuronal activity. Previous studies have established relationships between neuronal population activity and hemodynamic fluctuations^7,9–11,13,14^, yet population averaging may obscure heterogeneous neuronal contributions. Spatial mapping of individual neuronal contributions revealed heterogeneous predictive utility among neighboring neurons, highlighting the importance of neuronal identity in information-guided sampling. The substantial predictive performance of low-dimensional neuronal representations, together with the limited predictive utility of population-average activity, suggests that BOLD-relevant information resides in structured patterns of neuronal co-activity^3,24,25^. However, the comparable predictive performance of hub and randomly selected neurons suggests that network connectivity alone may be insufficient to identify informative neuronal subsets. Consistent with this observation, none of the 14 examined neuronal properties was significantly associated with neuronal informativeness after multiple-comparison correction. Although statistical power was limited, these findings motivate consideration of collective predictive contributions alongside individual neuronal characteristics. Furthermore, sample-size-matched comparisons revealed that combining positively and negatively BOLD-coupled neurons improved predictive performance in some, but not all, animals, highlighting the context-dependent contributions of functional heterogeneity. Given the diverse cellular mechanisms underlying neurovascular coupling^32–37^, integrating information-guided neuronal selection with cell-type-specific imaging, molecular characterization and vascular measurements could help elucidate the biological architecture underlying these relationships.

Several limitations warrant consideration. Neuronal recordings were restricted to layer 2/3 of the barrel cortex in five mice during a single sensory stimulation paradigm. Random partitioning of interpolated BOLD measurements may overestimate predictive performance because of temporal dependencies^22,38^, and the advantages of informed selection did not consistently generalize across animals or nonlocal BOLD signals. Moreover, the stricter validation framework simultaneously changed several methodological factors, preventing attribution of the performance reduction to temporal dependencies alone. Additionally, the primary functional ROI was defined using the complete recording session, including held-out trials, limiting the independence of its definition from test data. Sensitivity analyses using independently defined anatomical barrel-cortex ROIs did not reveal significant neuron-specific predictive information after multiple-comparison correction. These findings indicate that held-out-trial predictive performance was sensitive to ROI definition and motivate future validation using independently localized functional targets. The limited number of animals also restricts statistical power, and findings from the two animals exhibiting meaningful neuron-specific predictive information should be considered exploratory. Although sample-size-matched comparisons addressed the influence of neuronal subset size, the complementary contributions of positively and negatively coupled neurons remain animal-dependent and require further validation. Moreover, neuronal–BOLD coupling direction does not establish excitatory or inhibitory cellular identity, so direct cellular characterization is needed. Finally, neuronal selection was performed retrospectively using previously acquired recordings. Prospective experiments with selectively addressable recording systems are needed to establish whether information-guided neuronal selection can reduce acquisition costs while preserving predictive performance.

In conclusion, this study establishes a computational foundation for moving beyond measurement-intensive experimental paradigms toward information-efficient, objective-driven neural recording systems. By integrating neuronal selection with adaptive experimental strategies, future systems could jointly optimize which neurons to monitor, how many measurements to acquire, and how to allocate experimental resources. More broadly, our findings motivate a shift in experimental design from maximizing measurement capacity toward optimizing the biological information captured by neuronal recordings.

## Methods

### Experimental dataset and simultaneous calcium–fMRI recordings

We analyzed a publicly available dataset of simultaneous single-cell calcium imaging and brain-wide BOLD fMRI acquired in five awake mice by Ubaghs et al^15^. The dataset comprises calcium activity from layer 2/3 neurons in the barrel cortex recorded using GCaMP6f at 10 Hz, alongside whole-brain BOLD fMRI acquired with a repetition time (TR) of 1.5 s. Each fMRI acquisition comprised 680 volumes, except for one mouse with 480 volumes.

Each animal underwent 12 whisker air-puff stimulation trials. Calcium activity was recorded within 30-s windows surrounding each stimulation trial, with the imaging laser switched off between trials. The five animals contributed 41, 45, 47, 70 and 33 neurons, respectively, yielding 236 neuronal activity traces across animals.

For each animal, we analyzed 23 BOLD signals, including 20 anatomically defined regions distributed bilaterally across the dorsal and primary auditory cortices, primary and secondary motor cortices, barrel field, nose and upper-limb somatosensory cortices, secondary somatosensory cortex, striatum and thalamus. Additional signals included the whole-brain average, an out-of-brain control signal and the stimulus-activated barrel cortex. The latter served as the primary prediction target and was obtained from the original study’s processed data by averaging BOLD signals across voxels exhibiting stimulus-related activation (z ≥ 3.1).

Because the functional region of interest (ROI) was defined using the entire recording session, including held-out trials, its definition was not independent of the test data. To assess the sensitivity of predictive performance to ROI definition, we repeated the held-out-trial analyses using the bilateral atlas-defined barrel field (SSp-bfd) ROIs provided with the dataset, which were defined independently of stimulus-related BOLD responses.

This study involved secondary analysis of publicly available data and did not include additional animal experiments. Animal procedures were conducted under the ethical approvals described in the original study.

### Neuroimaging preprocessing and temporal alignment

To reproduce the original decoding framework, BOLD signals were expressed as relative signal changes:

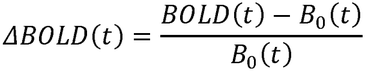

Where *B*_0_(*t*) represents the running median calculated over 120 consecutive volumes (180 s). BOLD signals were linearly interpolated onto calcium acquisition timestamps, yielding approximately 3,588 temporally aligned observations per animal, of which approximately 240 corresponded to directly acquired BOLD measurements. Linear interpolation was retained following comparisons with six alternative interpolation methods and smoothing-spline interpolation (**Supplementary Table 10**). Two complementary evaluation frameworks were employed. The first reproduced the original interpolation-based decoding approach as a common benchmark for comparing neuronal selection strategies. The second used only directly acquired BOLD measurements and held out complete experimental trials to assess predictive generalizability and reduce temporal dependence between training and testing observations^22^. Running-median normalization was applied to each complete BOLD time series, and linear interpolation was performed independently of neuronal activity and predictive model fitting. All data-dependent model parameters and feature transformations, including neuronal standardization, SVR hyperparameters, ridge regularization penalties, neuronal selection, regularization paths, neuronal–BOLD coupling signs, network measures and PCA, ICA and NMF decompositions, were estimated exclusively from training observations within each fold. However, running-median normalization and interpolation introduce temporal dependencies across observations assigned to different folds in the original time-point-based evaluation. Although these preprocessing operations were applied consistently across selection strategies, absolute predictive performance under this framework should be interpreted cautiously.

### Predictive modeling of BOLD fluctuations

Linear ε-insensitive support vector regression (SVR) was used to predict BOLD fluctuations from individual neuronal calcium activity. Separate models were constructed for each animal and BOLD target. Given a neuronal activity matrix *X* ∈ ℝ^T×N^, where *T* denotes the number of observations and *N* denotes the number of recorded neurons, predicted BOLD was expressed as

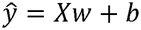

where *w* represents regression coefficients and *b* is the intercept. The SVR model minimized

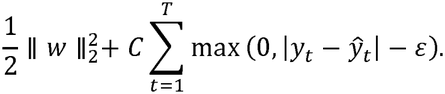

The box constraint and ε-insensitive loss parameters were determined from the interquartile range (IQR) of the training BOLD observations:

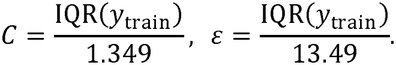

Models were implemented in Python using scikit-learn’s SVR with a linear kernel (LinearSVR for the permutation and neuronal-contribution analyses) and standardized neuronal inputs, with settings matched to MATLAB’s fitrsvm defaults. Key findings were replicated in MATLAB using fitrsvm. The original decoding framework employed random tenfold cross-validation across temporally aligned observations^15^. Within each fold, neuronal standardization parameters and BOLD-derived SVR hyperparameters were estimated exclusively from training observations and applied unchanged to held-out observations.

Statistical significance against chance was assessed using a permutation test. Neuronal activity was temporally shuffled 1,000 times per animal, with models refitted and evaluated using identical cross-validation partitions for each permutation. The empirical *p*-value was calculated as

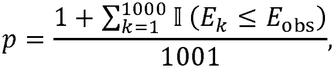

where *E*_*k*_ denotes the prediction error for permutation *k, E*_obs_ denotes the observed prediction error and I is the indicator function^39^.

### Neuronal contribution maps

To visualize the spatial distribution of predictive information (**Fig. 1e**), the unique contribution of each neuron was quantified as the decrease in R^2^ when that neuron was removed from the all-neuron model, using the time-point-based framework, the activated barrel-cortex target and identical tenfold partitions. The sign of each neuron’s coefficient in the all-neuron linear SVR fitted to all observations indicated whether it was positively or negatively weighted. Neurons were displayed using the spatial footprints and average field-of-view image provided with the dataset, which share the same pixel grid. Neuronal centroids lay within their own footprints in all animals (median distance from the footprint peak, 2 pixels; **Supplementary Fig. 1**). For display, the average image was divided by a Gaussian-smoothed copy of itself (σ = 20 pixels) to remove uneven illumination and contrast-enhanced using adaptive histogram equalization, making blood vessels visible; footprints were smoothed (Gaussian σ = 1.5 pixels) and outlined at 35% of their maximum. The six neurons with the largest contributions in each animal were filled according to their signed contribution.

### Evaluation of predictive performance

Predictive performance was quantified using the coefficient of determination and normalized root mean squared error (NRMSE). The coefficient of determination was calculated from pooled out-of-fold predictions:

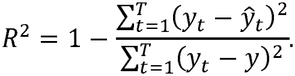

Here, *y*_*t*_ and *ŷ*_t_ denote observed and predicted BOLD, respectively, and *y* denotes mean observed BOLD. To maintain consistency with the original implementation^15^, NRMSE was defined as root mean squared prediction error normalized by the standard deviation of predicted BOLD, computed within each cross-validation fold and summarized as the median across folds:

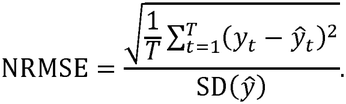

This normalization differs from conventional formulations that use the standard deviation of observed BOLD. Positive R^2^ indicates performance exceeding the mean-observation benchmark, whereas negative R^2^ indicates greater prediction error than this benchmark.

### Information-guided neuronal sampling framework

Given a recorded population of N neurons, the objective was to identify a subset S containing k neurons that maximized BOLD predictive performance:

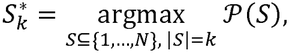

where *P*(*S*) denotes predictive performance. Because exhaustive evaluation of all combinations becomes computationally prohibitive, we compared sequential selection strategies that incrementally expanded an initial subset to approximate this optimization objective without guaranteeing a globally optimal solution^40^. At each iteration, an additional neuron was selected from the remaining candidates and the predictive model was updated. Neuronal selection was performed exclusively using training observations, with predictive performance evaluated on held-out observations.

### Conventional neuronal selection strategies

We evaluated three conventional neuronal selection strategies: random, correlation-based and residual-based forward stepwise selection. All strategies began with identical subsets of five randomly selected neurons. Ten starting subsets were evaluated per animal for the activated barrel cortex and two per animal and BOLD signal for other targets. Predictive performance was evaluated at subset sizes of 10, 15, 20 and 30 neurons. Neuronal selection was performed exclusively using training observations within each cross-validation fold.

Random selection served as a baseline, with additional neurons sequentially sampled from the remaining candidates without considering their relationship with BOLD or previously selected neurons. In contrast, correlation-based selection ranked candidate neurons according to the absolute Pearson correlation between their calcium activity and the target BOLD signal:

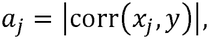

Where *x*_*j*_ denotes the calcium activity of candidate neuron *j*, and *y* denotes the target BOLD signal. Neurons with the highest scores were sequentially added, prioritizing individual relevance without explicitly accounting for redundancy among neurons^40^.

To account for information already represented by selected neurons, residual-based forward stepwise selection evaluated the incremental contribution of each remaining candidate^41^. At each iteration, let *S* denote the current subset of selected neurons and *X*_*S*_ their corresponding activity matrix. An orthonormal basis *Q* for the column space of *X*_*S*_ was obtained through QR decomposition. The residual BOLD signal was calculated as

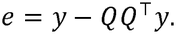

The activity of each remaining candidate neuron was orthogonalized against the selected subset:

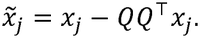

The next neuron was selected according to

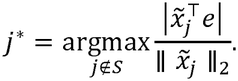

This procedure was repeated after incorporating each selected neuron. The selection criterion identifies the candidate providing the largest incremental reduction in least-squares residual error, accounting for information already represented by the selected subset. This formulation corresponds to orthogonal least-squares selection rather than classical orthogonal matching pursuit. Although neuronal selection was based on least-squares residuals, predictive performance was evaluated using SVR.

### Active-learning-based neuronal selection

We adapted active-learning strategies developed for regression and adaptive experimental design to neuronal subset selection^16–20^. Rather than selecting additional observations, the framework selected additional predictors. For each animal, 80% of time points formed the training pool and 20% formed the test partition. Each of 20 runs began with five randomly selected neurons, with one additional neuron selected at each iteration until the subset contained 30 neurons. Candidate neurons were evaluated exclusively using training observations, and predictive performance was assessed on held-out time points. Four active-learning strategies were compared with random selection: query by committee (QBC), expected model change (EMC), greedy sampling (GS) and representative-and-diverse sampling (RD).

QBC and EMC employed a committee of *B*=5 ridge regression models fitted to bootstrap samples of the training pool^20,42^. Each model was trained on *n* observations sampled with replacement using the currently selected neurons and standardized neuronal inputs, with a regularization penalty of *λ* =10^−3^*n*.

QBC prioritized neurons that explained prediction errors at time points exhibiting greater disagreement among committee members^23^. Given the prediction *p*_*b*_(*t*) of committee member *b* at time point *t*, committee disagreement was quantified as the variance across member predictions:

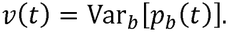

Disagreement weights were normalized to have a mean of one across training observations:

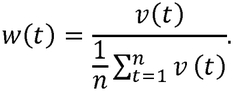

The committee prediction residual was calculated as

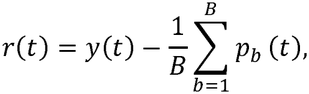

where *y*(*t*) denotes observed BOLD. Each remaining candidate neuron *j*, with standardized calcium activity *x*_*j*_(*t*), was assigned an acquisition score:

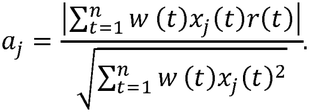

The next neuron was selected according to

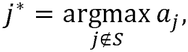

where *S* denotes the current subset of selected neurons. The committee was subsequently updated using the expanded neuronal subset.

In contrast, EMC evaluated candidate neurons according to the estimated change in committee predictions resulting from their inclusion in the current subset. For each committee member *b*, the prediction residual was calculated as

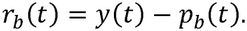

The incremental regression coefficient associated with adding candidate neuron *j* was approximated as

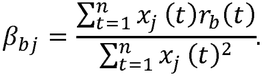

The acquisition score was defined as the mean estimated root mean squared change in predictions across committee members:

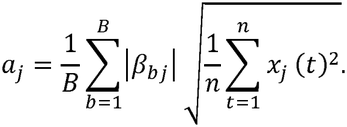

As in QBC, the candidate with the highest acquisition score was selected, and the committee was updated using the expanded neuronal subset. With standardized neuronal inputs, EMC prioritizes candidates exhibiting strong absolute associations with committee prediction residuals. Similar to residual-based forward stepwise selection, EMC therefore prioritizes neuronal information not adequately captured by existing predictors, although the two strategies differ in their treatment of candidate orthogonalization and model estimation. Unlike QBC and EMC, GS and RD prioritized diversity among neuronal activity traces without explicitly incorporating BOLD prediction errors. GS quantified the redundancy of each candidate neuron relative to the selected subset using the maximum absolute Pearson correlation:^17^

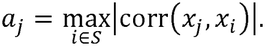

The next neuron was selected according to

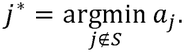

This criterion preferentially selected neurons with the lowest maximum similarity to the existing subset.

RD combined representativeness and diversity through clustering of neuronal activity traces. At each iteration, standardized neuronal activity traces from the training pool were partitioned into *d*+1 clusters using k-means clustering (SciPy kmeans2), where *d* denotes the number of currently selected neurons. Each neuron was represented as a point in the temporal feature space. Clustering was performed using Euclidean distance and k-means++ initialization^43^, with a single clustering run and a new random seed at each iteration. Clusters containing at least one previously selected neuron were excluded. Among the remaining nonempty clusters, the largest cluster was identified, and the candidate neuron closest to its centroid was selected. If no eligible cluster existed, a neuron was randomly selected from the remaining candidates. This procedure was repeated as the neuronal subset expanded.

### Quantification of neuronal sampling efficiency

Neuronal sampling efficiency was assessed by examining predictive performance as a function of subset size relative to random selection and the complete recorded neuronal population. The percentage of full-population predictive performance recovered using a subset of *k* neurons was calculated as

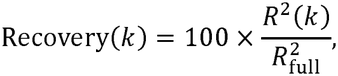

where *R*^2^(*k*) denotes the pooled leave-one-trial-out *R*^2^ for a subset of *k* neurons, averaged across five starting subsets, and 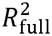 denotes the corresponding leave-one-trial-out *R*^2^ obtained using all recorded neurons in the same animal.

Recovery thresholds of 80%, 90% and 95% were evaluated separately in mice 3 and 5, which exhibited positive full-population predictive performance and evidence of incremental neuron-specific predictive information under held-out-trial evaluation. The minimum subset size required to reach a recovery threshold *τ*, where *τ* ∈ {0.80,0.90,0.95}, was defined as

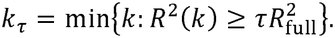

Recovery thresholds and corresponding subset sizes were calculated and reported separately for each animal.

Sampling efficiency was additionally quantified using the area under the prediction-error curve across successive subset sizes. For each active-learning run, test-set root mean squared error (RMSE) was evaluated at each subset size from 5 to 30 neurons. The area under the error curve (AUEC) was calculated using the trapezoidal rule:

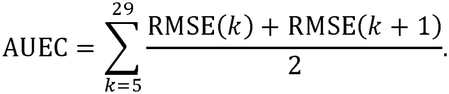

The AUEC was calculated without normalization, separately for each run, and compared between neuronal selection strategies within corresponding runs. Lower AUEC values indicated greater sampling efficiency through lower cumulative prediction error across the evaluated subset sizes.

### Held-out-trial evaluation of predictive generalizability

Because random cross-validation across interpolated time series can introduce temporal dependence between training and testing observations^22^, we implemented a complementary evaluation framework based on directly acquired BOLD measurements and held-out experimental trials. Only native BOLD measurements within trial windows were included, yielding 221 observations per animal except mouse 5, which contributed 192.

Calcium activity was convolved with a gamma-shaped hemodynamic response function (HRF) characterized by a peak latency of 2 s, a shape parameter of 4 and a duration of 6 s, and subsequently sampled at native BOLD acquisition timestamps. Calcium activity was recorded within 30-s windows separated by 20-s laser-off intervals, during which calcium activity was set to zero for convolution. Because the HRF kernel duration was shorter than the inter-window interval, convolution did not propagate neuronal activity across trial boundaries. Furthermore, the first BOLD measurement included in each trial window occurred 6 s after the window onset, ensuring that the convolution kernel associated with each evaluated BOLD measurement was entirely contained within its corresponding trial window.

Ridge regression was employed to accommodate correlations among neuronal predictors and mitigate overfitting^42^. Regression coefficients were estimated by minimizing

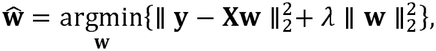

where **X** denotes the predictor matrix, **y** denotes the observed BOLD signal, **w** denotes the regression coefficients and *λ* denotes the regularization parameter.

Predictive performance was evaluated using nested leave-one-trial-out cross-validation across 14 trial windows per animal (12 stimulated and 2 unstimulated; 12 stimulated windows for mouse 5)^38^. In each outer iteration, one complete trial was reserved for testing, and the remaining trials were used for model development. The regularization parameter was optimized using an inner leave-one-trial-out cross-validation loop across 13 candidate values ranging from 10^−2^ to 10^4^.

In addition to the previously described neuronal selection strategies, rankings derived from the order in which predictors entered the least absolute shrinkage and selection operator (LASSO)^44^ and elastic-net regularization paths were evaluated. Within each outer cross-validation fold, neuronal standardization, neuronal selection, regularization-path estimation, neuronal–BOLD coupling signs and ridge penalty optimization were performed using training trials only. Similarly, principal component analysis (PCA), independent component analysis (ICA), non-negative matrix factorization (NMF) and neuronal network measures used to identify hub and peripheral neurons were estimated exclusively from the corresponding training trials. Predictive performance was quantified using pooled out-of-fold predictions across held-out trials.

### Assessment of neuron-specific predictive information

Three predictive models were compared: a reference model incorporating stimulus-locked regressors (one indicator per BOLD acquisition position within the trial window) and population-mean calcium activity; a neuronal model incorporating individual neuronal activity alone; and a combined model incorporating all predictors. The incremental predictive contribution of individual neuronal activity was quantified as

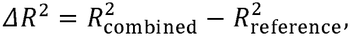

where positive values indicate improved prediction beyond stimulus-related and population-average signals.

Statistical significance was assessed using a condition-restricted trial-swap permutation procedure (*B* = 1,000). Individual neuronal activity was exchanged between trial windows of the same stimulus condition (stimulated or unstimulated), preserving within-window temporal structure while disrupting trial-specific neuronal–BOLD associations. For mouse 5, permutations were restricted to stimulated windows. Stimulus-locked regressors and population-mean calcium activity remained aligned with the original BOLD observations. For each permutation, the complete leave-one-trial-out evaluation was repeated, including neuronal standardization, inner-loop regularization optimization and model fitting.

The empirical one-sided permutation *p*-value was calculated as

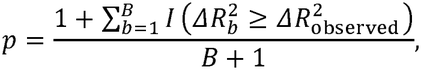

Where 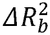 and 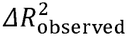 denote the permuted and observed incremental predictive contributions, respectively, and *I* (·)is the indicator function^39^.

Benjamini–Hochberg false discovery rate (FDR)^45^ was applied across all 115 animal–BOLD target combinations (five animals and 23 targets). For the prespecified primary target (activated barrel cortex), FDR correction was additionally performed across the five animals. FDR-adjusted significance was defined as *q* < 0.05.

### Reproducibility of neuronal selection

The reproducibility of neuronal selection was assessed using 20 random split-half partitions of experimental trials for each animal. Neuronal subsets were independently identified using each half of the trials, and predictive performance was evaluated using the complementary half. Agreement between the selected neuronal subsets was quantified using the Jaccard coefficient:

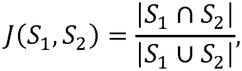

where *S*_1_ and *S*_2_ denote the neuronal subsets identified from the two complementary trial partitions, respectively. The Jaccard coefficient ranges from zero, indicating no overlap, to one, indicating identical neuronal subsets. To establish a chance-level reference, 200 pairs of random neuronal subsets were independently generated for each animal. Each random subset contained 10 neurons drawn from the complete recorded neuronal population of the corresponding animal, matching the size of the experimentally evaluated subsets. Observed Jaccard coefficients were compared with the corresponding animal-specific distribution of random-selection overlap.

### Characterization of informative neurons

We examined 14 neuronal properties: stimulus responsiveness, calcium transient rate, transient amplitude, activity skewness, spectral entropy, distance from the field-of-view center, distance to the nearest neuron, redundancy, population synchrony, neuronal–BOLD coupling strength, network strength, eigenvector centrality, participation coefficient and within-module degree z-score. Stimulus responsiveness was quantified using the *t* statistic of the trial-averaged response. Calcium transients were identified as upward crossings of two standard deviations in standardized neuronal traces. Transient rate was calculated as the number of onsets per minute, and amplitude as the mean activity above threshold. Spectral entropy was calculated as normalized Shannon entropy of the Welch power spectrum^46^ (10 Hz sampling, 256-sample segments). Redundancy was defined as the maximum absolute Pearson correlation with any other neuron, population synchrony as the correlation with the mean activity of all other neurons, and neuronal–BOLD coupling strength as the absolute Pearson correlation between HRF-convolved neuronal activity and activated barrel-cortex BOLD across all usable observations. Neuronal informativeness was quantified using residual-based forward stepwise selection of 10 neurons across 20 random halves of the stimulated trials. Selection scores were calculated by subtracting the selection rank from 10, dividing by 10, assigning zero to unselected neurons and averaging across partitions. For each animal, Spearman rank correlations between informativeness and each neuronal property were calculated and summarized across animals. Benjamini–Hochberg FDR correction was applied across the 14 properties. Associations with neuronal–BOLD coupling were interpreted cautiously because neuronal selection was itself guided by BOLD-related information.

### Neuronal network organization

Connectivity matrices were constructed separately for each animal using pairwise Pearson correlations between 10-Hz calcium activity traces within recorded windows:

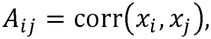

Where *x*_*i*_ and *x*_*j*_ denote the calcium activity traces of neurons *i* and *j*, respectively. Self-connections and negative correlations were set to zero, yielding positively weighted networks without additional thresholding.

Network organization was characterized using strength, eigenvector centrality, participation coefficient and within-module degree z-score. Strength was defined as the sum of positive connection weights, and eigenvector centrality was computed on the same weighted network. Communities were identified using the Louvain algorithm implemented in NetworkX (weighted, resolution = 1, random seed = 0). Participation coefficient and within-module degree z-score were calculated following Guimerà and Amaral.^47^ Network properties used for descriptive associations and examination of the distribution of informative neurons across communities were computed from all recorded calcium activity. For held-out-trial evaluation, connectivity matrices and neuronal strength rankings were recomputed exclusively from training-trial calcium activity within each outer cross-validation fold. Hub and peripheral subsets comprised the ten neurons with the highest and lowest strength, respectively, within each fold. Their predictive performance was compared with that of ten randomly selected neurons, averaged across 20 random draws.

### Population-level representations of neuronal activity

We compared individual neuronal predictors with population-level representations derived from principal component analysis (PCA)^48^, independent component analysis (ICA)^49^ and non-negative matrix factorization (NMF)^50^, implemented in scikit-learn. Five- and ten-component representations were evaluated. PCA components were ordered by explained variance, whereas ICA components had no intrinsic ordering. ICA was implemented using FastICA with a maximum of 2,000 iterations and a random seed of 0. NMF used non-negative double singular value decomposition with average filling (NNDSVDA) initialization, a maximum of 2,000 iterations and a random seed of 0.

Within each outer cross-validation fold, PCA, ICA and NMF transformations were estimated exclusively from calcium activity within training-trial windows and subsequently applied to training and held-out trials. To ensure non-negative inputs for NMF, calcium activity was shifted by subtracting the minimum value observed in the training data. Held-out calcium activity was shifted using the same constant and clipped at zero.

Component time series were convolved with the HRF and sampled at native BOLD acquisition timestamps. Predictive performance was evaluated using ridge regression and leave-one-trial-out cross-validation and compared with the population mean, hub neurons, peripheral neurons and the complete recorded neuronal population. These analyses evaluated representational compression rather than acquisition savings because components were derived from the complete recorded neuronal population.

### Predictive contributions of positively and negatively BOLD-coupled neurons

Neurons were categorized according to the sign of their Pearson correlation with activated barrel-cortex BOLD:

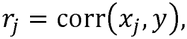

Where *x*_*j*_ denotes the activity of neuron *j* and *y* denotes the target BOLD signal. Neurons with positive and negative correlation coefficients were classified as positively and negatively coupled, respectively. Correlation coefficients and coupling signs were estimated exclusively from training trials within each outer cross-validation fold.

Six neuronal subsets were evaluated: five positively coupled neurons, five negatively coupled neurons, ten positively coupled neurons, ten negatively coupled neurons, a mixed subset of five positively and five negatively coupled neurons, and ten randomly selected neurons. Within each coupling category, neurons were ranked by correlation magnitude, and those with the strongest coupling were selected. If fewer neurons of the required sign were available, all eligible neurons were included; this condition did not occur for the activated barrel cortex.

Predictive performance was evaluated using ridge regression and leave-one-trial-out cross-validation. Random-selection performance was averaged across 20 draws. Stimulus responsiveness was compared between positively and negatively coupled neurons using the *t* statistic of trial-averaged calcium responses. Coupling signs were interpreted as functional relationships with BOLD rather than indicators of excitatory or inhibitory neuronal identity^36,37^.

### Statistical analysis and reproducibility

Individual animals were treated as independent biological observations (n = 5). Neurons, trials and computational repetitions were not treated as independent biological replicates. Predictive performance was averaged across starting subsets or runs within each animal before group-level comparisons. Neuronal selection strategies were compared using two-sided paired *t*-tests across animals, and individual-animal results were retained to characterize inter-animal variability.

Multiple-comparison corrections were performed separately for three comparison families using the Benjamini–Hochberg procedure to control the false discovery rate (FDR): (1) conventional neuronal selection strategies versus random selection under time-point-based evaluation (two strategies across four subset sizes; eight comparisons); (2) active-learning strategies versus random selection under time-point-based evaluation (four strategies across four subset sizes; 16 comparisons); and (3) informed neuronal selection strategies versus random selection under held-out-trial evaluation (five strategies across four subset sizes; 20 comparisons). The evaluated subset sizes were 10, 15, 20 and 30 neurons.

Associations between neuronal informativeness and neuronal properties were assessed using Spearman rank correlations, with FDR correction across the 14 properties. Permutation-based assessments of incremental neuron-specific predictive information were corrected across all 115 animal–BOLD target combinations using Benjamini–Hochberg. A separate FDR correction across the five animals was performed for the prespecified primary target, the activated barrel cortex. Statistical significance was defined at *p* < 0.05 for unadjusted tests and at adjusted *p* < 0.05 or *q* < 0.05 following FDR correction, respectively. Given the limited number of independent animals, group-level statistical findings were interpreted cautiously. With five animals, the minimum attainable two-sided *p*-value for an exact sign-flip test is 0.0625. Analyses restricted to animals exhibiting evidence of neuron-specific predictive information were considered exploratory and conditional on observed performance. Nonsignificant differences between reduced neuronal subsets and the complete population were not interpreted as formal evidence of equivalence.

Analyses were performed using Python 3.13 with NumPy 2.5, SciPy 1.18, scikit-learn 1.9, pandas 3.0, NetworkX 3.7 and statsmodels 0.15. MATLAB R2025b (version 25.2.0.3150157, Update 4) was used for replication of the support vector regression analyses using fitrsvm. Random number generation was controlled using NumPy’s default_rng, with deterministic seeds for starting subsets (1,000 × animal index + subset index), random tenfold partitions (100 + animal index), trial-swap permutations (1,234 + animal index) and time-shuffle permutations (10,000 × animal index + permutation index).

## Data availability

The dataset is publicly available through Figshare under DOI 10.6084/m9.figshare.31389115.

## Code availability

All analysis code is available at https://github.com/SENDI-Lab/camri-neuron-bold-reanalysis. The repository contains code only; all derived data and results reported here can be regenerated from the publicly available dataset using these scripts.

