## Supplemental Information for "Information-guided neuronal sampling for efficient prediction of brain hemodynamics"

Table of Content

**Supplementary Methods and Results**

1. Dataset and recording design

2. Statistical testing and multiple-comparison correction

3. Neuronal contribution maps and verification of neuron positions

4. Choice of BOLD interpolation

5. Independence of preprocessing between training and test trials

**Supplementary Tables**

Supplementary Table 1: Dataset summary

Supplementary Table 2: Recorded versus temporally shuffled neuronal activity (Fig. 1b)

Supplementary Table 3: Informed selection versus random selection, time-point-based framework (Fig. 2; family F1, 8 tests)

Supplementary Table 4: Active-learning strategies versus random sampling, time-point-based framework (Fig. 3; family F2, 16 tests)

Supplementary Table 5: Selection strategies versus random selection, held-out-trial framework (family F3, 20 tests)

Supplementary Table 6: Neuron-specific predictive information on held-out trials for all 115 mouse–target combinations (Fig. 4b)

Supplementary Table 7: Association between neuronal properties and informativeness (14 properties)

Supplementary Table 8: Neurons needed to recover 80%, 90% and 95% of full-population performance on held-out trials (Fig. 4c,d)

Supplementary Table 9: Held-out-trial R² for population-level and coupling-defined neuronal sets, activated barrel cortex (Fig. 5a,b)

Supplementary Table 10: Effect of the BOLD interpolation method on all-neuron predictive performance (activated barrel cortex, time-point-based framework)

**Supplementary Figures**

Supplementary Figure 1. Verification of neuron positions

**Supplementary References**

**Supplementary Methods and Results**

**Dataset and recording design:** We reanalyzed the simultaneous single-cell calcium imaging and BOLD fMRI dataset of Ubaghs et al.¹, comprising five awake mice with 33–70 neurons each (236 neurons in total) recorded with GCaMP6f at 10 Hz in layer 2/3 of the barrel cortex during whole-brain BOLD fMRI (TR = 1.5 s). Calcium was recorded in 30-s windows surrounding each trial, with the laser switched off between windows. Four mice had 14 windows (12 with whisker stimulation and 2 without stimulation) and one mouse (mouse 5) had 12 stimulated windows. For the held-out-trial framework, a BOLD volume was considered usable when the preceding 6 s of calcium were recorded, yielding 221 usable volumes per mouse (192 for mouse 5). Supplementary Table 1 summarizes the data per mouse.

**Statistical testing and multiple-comparison correction:** Unless otherwise stated, p values reported in the main text and in Supplementary Tables 2–9 are nominal (uncorrected). Corrected values are reported alongside them: q denotes Benjamini–Hochberg false discovery rate (FDR)-adjusted values² and both were computed with statsmodels^3^. Corrections were applied separately within each family of related tests: (i) informed versus random selection in the time-point-based framework (Fig. 2; 2 strategies × 4 subset sizes = 8 tests; Supplementary Table 3); (ii) active-learning strategies versus random sampling (Fig. 3; 4 strategies × 4 subset sizes = 16 tests; Supplementary Table 4); (iii) selection strategies versus random selection on held-out trials (5 strategies × 4 subset sizes = 20 tests; Supplementary Table 5); (iv) neuron-specific predictive information across all 115 mouse–BOLD target combinations (5 mice × 23 targets; Supplementary Table 6), together with the prespecified primary family of the activated barrel cortex across the five mice; and (v) the 14 neuronal properties (Supplementary Table 7). Permutation p values were computed as (1 + number of permutations with a statistic at least as extreme as observed)/(1 + number of permutations)⁵, so that 0.001 is the smallest attainable value with 1,000 permutations. Group comparisons used two-sided paired t-tests across mice; with n = 5, an exact sign-flip test cannot reach p < 0.0625 even when all five mice agree, so group-level results should be interpreted together with the per-mouse values.

**Neuronal contribution maps and verification of neuron positions:** The unique contribution of each neuron (Fig. 1e) was quantified as the decrease in cross-validated R² when that neuron was removed from the all-neuron model (linear support vector regression, activated barrel cortex, time-point-based framework, identical tenfold partitions), and its sign was taken from the neuron’s coefficient in the all-neuron model. Neuron footprints, neuron centroids and the average field-of-view image of each mouse were taken directly from the dataset of Ubaghs et al.¹ (microscopy.mat; “cellmaps” and “average_image”), which share one pixel grid. No image content was generated; images were displayed either unaltered (Supplementary Fig. 1) or with brightness and contrast adjusted for display (Fig. 1e). To verify the neuron positions, each centroid was overlaid on the average image together with all footprints (Supplementary Fig. 1). Every centroid lay within its own footprint in all five mice (41/41, 45/45, 47/47, 70/70 and 33/33 neurons), with a median distance from the footprint peak of 1.7–2.6 pixels.

**Choice of BOLD interpolation:** In the time-point-based framework, BOLD (TR = 1.5 s) was interpolated onto the 10-Hz calcium timestamps. We compared linear interpolation with five alternatives (nearest-neighbour, quadratic, cubic-spline, PCHIP and smoothing-spline interpolation) by refitting the all-neuron model for the activated barrel cortex with identical tenfold partitions (Supplementary Table 10). Among the methods that pass through every measured BOLD value, linear interpolation gave the highest cross-validated R² in every mouse. The smoothing spline, which does not pass through the measured values and therefore changes the prediction target, gave higher R² in four mice and lower R² in mouse 3. Linear interpolation was therefore retained, as in the original study¹.

**Independence of preprocessing between training and test trials:** In the time-point-based framework, ΔBOLD was computed with a running median over 120 volumes (180 s) applied to the complete BOLD series and linearly interpolated onto calcium timestamps, as in the original study¹. Both operations are label-free and use no calcium data or fitted parameters, but they span neighbouring time points that fall into different cross-validation folds. In the held-out-trial framework, BOLD was expressed as percentage signal change relative to the median of the complete run, and slow drift (second-order polynomial) and head-motion parameters were regressed out across the complete run. These steps also use no calcium data, model parameters or neuron selection, and all learned quantities (neuronal standardization, ridge penalties, neuron selection, regularization paths, coupling signs, correlation networks and PCA/ICA/NMF decompositions) were estimated from training trials only. Because normalization and nuisance regression were computed on the complete run, preprocessing was not strictly independent between training and test trials; the held-out-trial results therefore exclude leakage through model fitting and feature selection, but not through run-level BOLD preprocessing.

**Supplementary Tables**

**Supplementary Table 1.**

*Dataset summary*

| **Mouse** | **Subject ID** | **Neurons** | **fMRI volumes** | **Trial windows (stimulated + unstimulated)** | **Usable BOLD readings (held-out-trial framework)** |
| --- | --- | --- | --- | --- | --- |
| 1 | d04112022_bi1809 | 41 | 680 | 12 + 2 | 221 |
| 2 | d04112022_bi1929 | 45 | 680 | 12 + 2 | 221 |
| 3 | d04112022_bi2022 | 47 | 680 | 12 + 2 | 221 |
| 4 | d06112022_bi2021 | 70 | 680 | 12 + 2 | 221 |
| 5 | d10112024_bi6431 | 33 | 480 | 12 + 0 | 192 |

Calcium was recorded in 30-s windows around each trial (laser off between windows). Usable readings are BOLD volumes for which the preceding 6 s of calcium were recorded.

**Supplementary Table 2.**

*Recorded versus temporally shuffled neuronal activity (Fig. 1b)*

| **Mouse** | **NRMSE, recorded** | **NRMSE, shuffled (mean)** | **NRMSE, shuffled (SD)** | **NRMSE, best shuffle** | **R², recorded** | **Shuffles** | **p** |
| --- | --- | --- | --- | --- | --- | --- | --- |
| 1 | 3.243 | 12.122 | 1.250 | 8.485 | 0.067 | 1000 | 0.001 |
| 2 | 1.103 | 7.788 | 0.736 | 5.873 | 0.421 | 1000 | 0.001 |
| 3 | 0.810 | 10.004 | 0.854 | 7.684 | 0.628 | 1000 | 0.001 |
| 4 | 1.285 | 6.827 | 0.458 | 5.609 | 0.388 | 1000 | 0.001 |
| 5 | 1.786 | 10.459 | 1.135 | 7.477 | 0.233 | 1000 | 0.001 |

Linear SVR, activated barrel cortex, tenfold cross-validation with identical folds for recorded and shuffled data. p = (1 + number of shuffles with NRMSE ≤ recorded NRMSE)/(1 + number of shuffles); 0.001 is the smallest attainable value with 1,000 shuffles.

**Supplementary Table 3.**

*Informed selection versus random selection, time-point-based framework (Fig. 2; family F1, 8 tests)*

| **Comparison** | **Neurons** | **Mean ΔR²** | **Mice better** | **p** | **q (BH)** |
| --- | --- | --- | --- | --- | --- |
| correlation ranking vs random | 10 | 0.126 | 5/5 | 0.029 | 0.040 |
| correlation ranking vs random | 15 | 0.106 | 5/5 | 0.030 | 0.040 |
| correlation ranking vs random | 20 | 0.077 | 5/5 | 0.021 | 0.040 |
| correlation ranking vs random | 30 | 0.033 | 5/5 | 0.049 | 0.049 |
| forward stepwise vs random | 10 | 0.146 | 5/5 | 0.019 | 0.040 |
| forward stepwise vs random | 15 | 0.138 | 5/5 | 0.012 | 0.040 |
| forward stepwise vs random | 20 | 0.120 | 5/5 | 0.011 | 0.040 |
| forward stepwise vs random | 30 | 0.068 | 5/5 | 0.049 | 0.049 |

Two-sided paired t-tests across five mice; correction within the family of 8 tests. With n = 5, an exact sign-flip test cannot reach p < 0.0625 even when all five mice agree.

**Supplementary Table 4.**

*Active-learning strategies versus random sampling, time-point-based framework (Fig. 3; family F2, 16 tests)*

| **Comparison** | **Neurons** | **Mean ΔR²** | **Mice better** | **p** | **q (BH)** |
| --- | --- | --- | --- | --- | --- |
| greedy sampling vs random | 10 | -0.024 | 0/5 | 0.118 | 0.147 |
| greedy sampling vs random | 15 | -0.031 | 0/5 | 0.016 | 0.049 |
| greedy sampling vs random | 20 | -0.029 | 0/5 | 0.001 | 0.016 |
| greedy sampling vs random | 30 | -0.004 | 1/5 | 0.821 | 0.821 |
| representative & diverse vs random | 10 | 0.016 | 4/5 | 0.258 | 0.276 |
| representative & diverse vs random | 15 | 0.012 | 4/5 | 0.148 | 0.169 |
| representative & diverse vs random | 20 | 0.016 | 5/5 | 0.032 | 0.057 |
| representative & diverse vs random | 30 | 0.008 | 4/5 | 0.119 | 0.147 |
| query by committee vs random | 10 | 0.119 | 5/5 | 0.027 | 0.054 |
| query by committee vs random | 15 | 0.102 | 5/5 | 0.022 | 0.049 |
| query by committee vs random | 20 | 0.087 | 5/5 | 0.019 | 0.049 |
| query by committee vs random | 30 | 0.055 | 5/5 | 0.051 | 0.077 |
| expected model change vs random | 10 | 0.140 | 5/5 | 0.016 | 0.049 |
| expected model change vs random | 15 | 0.130 | 5/5 | 0.009 | 0.049 |
| expected model change vs random | 20 | 0.116 | 5/5 | 0.011 | 0.049 |
| expected model change vs random | 30 | 0.066 | 5/5 | 0.053 | 0.077 |

EMC, expected model change; QBC, query by committee; RD, representativeness–diversity; GS, greedy sampling. Two-sided paired t-tests across five mice; correction within the family of 16 tests.

**Supplementary Table 5.**

*Neuron-specific predictive information on held-out trials for all 115 mouse–target combinations (Fig. 4b)*

| **BOLD target** | **Mouse** | **R² reference** | **R² neurons** | **R² combined** | **ΔR²** | **Null 95th pct** | **p** | **q (primary)** | **q (115)** |
| --- | --- | --- | --- | --- | --- | --- | --- | --- | --- |
| SSpbfd_activated | 1 | -0.129 | -0.001 | -2.0e-04 | 0.129 | 0.136 | 0.061 | 0.102 | 0.467 |
| SSpbfd_activated | 2 | -0.013 | -0.031 | -0.056 | -0.044 | 0.105 | 0.773 | 0.773 | 0.993 |
| SSpbfd_activated | 3 | 0.083 | 0.188 | 0.230 | 0.147 | 0.141 | 0.042 | 0.102 | 0.407 |
| SSpbfd_activated | 4 | 0.021 | -0.092 | -0.076 | -0.097 | 0.059 | 0.660 | 0.773 | 0.993 |
| SSpbfd_activated | 5 | -0.064 | 0.190 | 0.106 | 0.170 | 0.054 | 0.003 | 0.015 | 0.172 |
| SSpbfd_contra | 1 | -0.051 | -0.093 | -0.079 | -0.028 | 0.042 | 0.832 | – | 0.993 |
| SSpbfd_contra | 2 | -0.028 | -0.073 | -0.045 | -0.017 | 0.005 | 0.776 | – | 0.993 |
| SSpbfd_contra | 3 | 0.029 | -0.036 | -0.024 | -0.054 | 0.002 | 0.450 | – | 0.993 |
| SSpbfd_contra | 4 | -0.041 | 0.006 | -0.030 | 0.011 | 0.006 | 0.043 | – | 0.407 |
| SSpbfd_contra | 5 | -0.023 | -0.003 | -0.012 | 0.010 | 0.012 | 0.060 | – | 0.467 |
| SSpbfd_ipsi | 1 | -0.096 | -0.157 | -0.167 | -0.071 | 0.029 | 0.842 | – | 0.993 |
| SSpbfd_ipsi | 2 | 0.075 | 0.019 | 0.024 | -0.051 | 0.004 | 0.201 | – | 0.726 |
| SSpbfd_ipsi | 3 | -0.039 | -0.070 | -0.074 | -0.035 | 0.012 | 0.925 | – | 0.993 |
| SSpbfd_ipsi | 4 | -0.036 | -0.048 | -0.048 | -0.012 | 0.013 | 0.505 | – | 0.993 |
| SSpbfd_ipsi | 5 | -0.005 | -0.027 | -0.033 | -0.028 | 0.041 | 0.690 | – | 0.993 |
| AUDd_contra | 1 | -0.028 | -0.067 | -0.101 | -0.073 | 0.025 | 0.992 | – | 0.994 |
| AUDd_contra | 2 | -0.030 | -0.081 | -0.083 | -0.052 | 0.027 | 0.671 | – | 0.993 |
| AUDd_contra | 3 | 0.152 | -0.028 | 0.005 | -0.147 | -0.026 | 0.622 | – | 0.993 |
| AUDd_contra | 4 | -0.063 | -0.050 | -0.049 | 0.015 | 0.079 | 0.212 | – | 0.726 |
| AUDd_contra | 5 | -0.035 | 0.041 | -0.009 | 0.026 | 0.021 | 0.037 | – | 0.407 |
| AUDd_ipsi | 1 | -0.048 | -0.055 | -0.050 | -0.002 | 0.016 | 0.215 | – | 0.726 |
| AUDd_ipsi | 2 | -0.063 | -0.237 | -0.176 | -0.113 | 0.001 | 0.951 | – | 0.993 |
| AUDd_ipsi | 3 | -0.027 | 0.020 | 0.027 | 0.054 | 0.082 | 0.090 | – | 0.608 |
| AUDd_ipsi | 4 | -0.039 | -0.050 | -0.051 | -0.012 | 0.015 | 0.475 | – | 0.993 |
| AUDd_ipsi | 5 | 0.024 | -0.052 | -0.021 | -0.045 | 0.051 | 0.746 | – | 0.993 |
| AUDp_contra | 1 | -0.030 | -0.026 | -0.029 | 0.001 | 0.029 | 0.512 | – | 0.993 |
| AUDp_contra | 2 | 0.011 | -0.060 | -0.076 | -0.086 | 0.025 | 0.555 | – | 0.993 |
| AUDp_contra | 3 | 0.230 | -0.050 | 0.005 | -0.225 | -0.044 | 0.811 | – | 0.993 |
| AUDp_contra | 4 | -0.072 | -0.079 | -0.077 | -0.005 | 0.108 | 0.452 | – | 0.993 |
| AUDp_contra | 5 | -0.048 | 0.012 | -0.015 | 0.032 | 0.028 | 0.046 | – | 0.407 |
| AUDp_ipsi | 1 | -0.036 | -0.035 | -0.031 | 0.006 | 0.022 | 0.169 | – | 0.719 |
| AUDp_ipsi | 2 | -0.093 | -0.180 | -0.138 | -0.045 | 0.059 | 0.856 | – | 0.993 |
| AUDp_ipsi | 3 | -0.026 | -0.009 | 0.002 | 0.029 | 0.081 | 0.159 | – | 0.719 |
| AUDp_ipsi | 4 | -0.041 | -0.052 | -0.054 | -0.013 | 0.004 | 0.435 | – | 0.993 |
| AUDp_ipsi | 5 | -0.024 | -0.023 | -0.023 | 0.001 | 0.007 | 0.158 | – | 0.719 |
| MOp_contra | 1 | -0.030 | -0.077 | -0.076 | -0.046 | 0.067 | 0.678 | – | 0.993 |
| MOp_contra | 2 | -0.025 | -0.012 | -0.015 | 0.010 | 0.047 | 0.208 | – | 0.726 |
| MOp_contra | 3 | -0.045 | -0.028 | -0.026 | 0.019 | 0.044 | 0.272 | – | 0.868 |
| MOp_contra | 4 | -0.082 | -0.057 | -0.056 | 0.027 | 0.119 | 0.539 | – | 0.993 |
| MOp_contra | 5 | -0.065 | -0.044 | -0.063 | 0.002 | 0.030 | 0.550 | – | 0.993 |
| MOp_ipsi | 1 | -0.081 | -0.152 | -0.148 | -0.067 | 0.043 | 0.860 | – | 0.993 |
| MOp_ipsi | 2 | -0.020 | -0.052 | -0.037 | -0.017 | 0.005 | 0.951 | – | 0.993 |
| MOp_ipsi | 3 | -0.040 | -0.052 | -0.053 | -0.013 | 0.049 | 0.944 | – | 0.993 |
| MOp_ipsi | 4 | 0.018 | -0.123 | -0.121 | -0.139 | 0.054 | 0.666 | – | 0.993 |
| MOp_ipsi | 5 | -0.023 | -0.006 | -0.009 | 0.014 | 0.008 | 0.034 | – | 0.407 |
| MOs_contra | 1 | -0.033 | -0.064 | -0.056 | -0.023 | 0.066 | 0.320 | – | 0.949 |
| MOs_contra | 2 | -0.034 | 0.083 | 0.044 | 0.077 | 0.065 | 0.035 | – | 0.407 |
| MOs_contra | 3 | -0.024 | -0.019 | -0.019 | 0.005 | 0.010 | 0.510 | – | 0.993 |
| MOs_contra | 4 | -0.122 | -0.061 | -0.059 | 0.063 | 0.138 | 0.474 | – | 0.993 |
| MOs_contra | 5 | -0.048 | -0.040 | -0.035 | 0.013 | 0.024 | 0.078 | – | 0.560 |
| MOs_ipsi | 1 | -0.087 | -0.101 | -0.128 | -0.041 | 0.044 | 0.581 | – | 0.993 |
| MOs_ipsi | 2 | -0.033 | -0.063 | -0.058 | -0.026 | 0.040 | 0.586 | – | 0.993 |
| MOs_ipsi | 3 | -0.025 | -0.023 | -0.022 | 0.003 | 0.034 | 0.643 | – | 0.993 |
| MOs_ipsi | 4 | -0.029 | -0.079 | -0.071 | -0.043 | 0.064 | 0.444 | – | 0.993 |
| MOs_ipsi | 5 | -0.028 | -0.037 | -0.026 | 0.001 | 0.017 | 0.294 | – | 0.913 |
| SSpn_contra | 1 | 0.007 | 0.068 | -0.006 | -0.013 | 0.064 | 0.322 | – | 0.949 |
| SSpn_contra | 2 | 0.115 | -0.098 | -0.071 | -0.186 | -0.028 | 0.572 | – | 0.993 |
| SSpn_contra | 3 | 0.096 | 0.036 | 0.065 | -0.031 | -0.051 | 0.022 | – | 0.407 |
| SSpn_contra | 4 | -0.013 | -0.209 | -0.104 | -0.090 | 0.099 | 0.458 | – | 0.993 |
| SSpn_contra | 5 | -0.010 | -0.008 | -0.004 | 0.006 | 0.043 | 0.191 | – | 0.726 |
| SSpn_ipsi | 1 | -0.115 | -0.166 | -0.166 | -0.051 | 0.039 | 0.797 | – | 0.993 |
| SSpn_ipsi | 2 | 0.028 | -0.042 | -0.062 | -0.090 | 0.027 | 0.886 | – | 0.993 |
| SSpn_ipsi | 3 | -0.059 | -0.077 | -0.070 | -0.011 | 0.087 | 0.823 | – | 0.993 |
| SSpn_ipsi | 4 | -0.054 | -0.070 | -0.132 | -0.079 | 0.048 | 0.897 | – | 0.993 |
| SSpn_ipsi | 5 | 0.060 | -0.049 | -0.097 | -0.156 | 0.015 | 0.959 | – | 0.993 |
| SSpul_contra | 1 | -0.065 | -0.137 | -0.112 | -0.048 | 0.029 | 0.906 | – | 0.993 |
| SSpul_contra | 2 | -0.041 | -0.131 | -0.081 | -0.040 | 0.008 | 0.904 | – | 0.993 |
| SSpul_contra | 3 | -0.029 | -0.060 | -0.069 | -0.039 | 0.064 | 0.861 | – | 0.993 |
| SSpul_contra | 4 | -0.058 | -0.091 | -0.084 | -0.026 | 0.042 | 0.671 | – | 0.993 |
| SSpul_contra | 5 | -0.018 | -0.021 | -0.022 | -0.004 | 1.7e-04 | 0.681 | – | 0.993 |
| SSpul_ipsi | 1 | -0.082 | -0.118 | -0.145 | -0.062 | 0.022 | 0.765 | – | 0.993 |
| SSpul_ipsi | 2 | 0.096 | -0.114 | -0.110 | -0.206 | 0.002 | 0.814 | – | 0.993 |
| SSpul_ipsi | 3 | -0.032 | -0.034 | -0.028 | 0.004 | 0.026 | 0.581 | – | 0.993 |
| SSpul_ipsi | 4 | -0.023 | -0.068 | -0.079 | -0.056 | 0.024 | 0.454 | – | 0.993 |
| SSpul_ipsi | 5 | 0.081 | -0.058 | -0.055 | -0.136 | 0.018 | 0.928 | – | 0.993 |
| SSs_contra | 1 | -0.032 | 0.006 | 0.003 | 0.035 | 0.018 | 0.023 | – | 0.407 |
| SSs_contra | 2 | 0.021 | -0.037 | 0.003 | -0.018 | 0.032 | 0.146 | – | 0.719 |
| SSs_contra | 3 | 0.043 | 0.012 | 0.033 | -0.010 | 0.022 | 0.190 | – | 0.726 |
| SSs_contra | 4 | -0.047 | -0.063 | -0.061 | -0.015 | 0.051 | 0.345 | – | 0.991 |
| SSs_contra | 5 | -0.022 | 0.040 | 0.039 | 0.061 | 0.023 | 0.010 | – | 0.383 |
| SSs_ipsi | 1 | -0.089 | -0.175 | -0.189 | -0.100 | 0.035 | 0.964 | – | 0.993 |
| SSs_ipsi | 2 | 0.147 | -0.043 | -0.061 | -0.208 | -0.034 | 0.720 | – | 0.993 |
| SSs_ipsi | 3 | -0.050 | -0.069 | -0.054 | -0.004 | 0.068 | 0.553 | – | 0.993 |
| SSs_ipsi | 4 | -0.055 | -0.067 | -0.067 | -0.012 | 0.031 | 0.613 | – | 0.993 |
| SSs_ipsi | 5 | 0.005 | -0.087 | -0.067 | -0.072 | 0.066 | 0.976 | – | 0.993 |
| STR_contra | 1 | -0.068 | -0.127 | -0.096 | -0.027 | 0.062 | 0.880 | – | 0.993 |
| STR_contra | 2 | 0.049 | 0.006 | 0.026 | -0.024 | 0.039 | 0.177 | – | 0.726 |
| STR_contra | 3 | 0.172 | -0.045 | 0.017 | -0.154 | -0.029 | 0.507 | – | 0.993 |
| STR_contra | 4 | -0.020 | -0.190 | -0.164 | -0.144 | 0.126 | 0.926 | – | 0.993 |
| STR_contra | 5 | 0.003 | 0.071 | 0.083 | 0.081 | 0.023 | 0.003 | – | 0.172 |
| STR_ipsi | 1 | -0.084 | -0.030 | -0.049 | 0.035 | 0.076 | 0.115 | – | 0.661 |
| STR_ipsi | 2 | -0.050 | 0.124 | 0.059 | 0.109 | 0.064 | 0.026 | – | 0.407 |
| STR_ipsi | 3 | -0.043 | -0.041 | -0.036 | 0.007 | 0.038 | 0.105 | – | 0.661 |
| STR_ipsi | 4 | -0.049 | -0.030 | -0.024 | 0.025 | 0.074 | 0.159 | – | 0.719 |
| STR_ipsi | 5 | -0.062 | -0.025 | -0.078 | -0.016 | 0.036 | 0.805 | – | 0.993 |
| TH_contra | 1 | -0.066 | -0.135 | -0.136 | -0.070 | 0.054 | 0.928 | – | 0.993 |
| TH_contra | 2 | 0.048 | -0.072 | -0.073 | -0.121 | 0.063 | 0.884 | – | 0.993 |
| TH_contra | 3 | -0.015 | -0.134 | -0.138 | -0.123 | 0.089 | 0.975 | – | 0.993 |
| TH_contra | 4 | -0.086 | -0.088 | -0.092 | -0.006 | 0.165 | 0.651 | – | 0.993 |
| TH_contra | 5 | -0.029 | -0.029 | -0.004 | 0.025 | 0.064 | 0.111 | – | 0.661 |
| TH_ipsi | 1 | -0.102 | -0.164 | -0.164 | -0.062 | 0.105 | 0.891 | – | 0.993 |
| TH_ipsi | 2 | -0.018 | -0.186 | -0.216 | -0.198 | 0.050 | 0.994 | – | 0.994 |
| TH_ipsi | 3 | -0.049 | -0.059 | -0.061 | -0.012 | 0.046 | 0.795 | – | 0.993 |
| TH_ipsi | 4 | -0.040 | -0.203 | -0.153 | -0.112 | 0.091 | 0.940 | – | 0.993 |
| TH_ipsi | 5 | -0.028 | 0.068 | 0.031 | 0.059 | 0.040 | 0.021 | – | 0.407 |
| background | 1 | -0.026 | -0.077 | -0.076 | -0.050 | 4.5e-04 | 0.948 | – | 0.993 |
| background | 2 | -0.008 | -0.046 | -0.014 | -0.006 | 0.010 | 0.704 | – | 0.993 |
| background | 3 | -0.017 | -0.028 | -0.018 | -0.001 | 0.001 | 0.166 | – | 0.719 |
| background | 4 | -0.010 | -0.022 | -0.023 | -0.013 | 0.003 | 0.910 | – | 0.993 |
| background | 5 | -0.019 | -0.023 | -0.023 | -0.004 | 0.020 | 0.442 | – | 0.993 |
| global | 1 | -0.068 | -0.145 | -0.144 | -0.076 | 0.020 | 0.886 | – | 0.993 |
| global | 2 | 0.103 | 0.013 | 0.034 | -0.068 | 0.047 | 0.482 | – | 0.993 |
| global | 3 | -0.013 | -0.040 | -0.032 | -0.019 | 0.042 | 0.878 | – | 0.993 |
| global | 4 | -0.107 | -0.062 | -0.054 | 0.053 | 0.118 | 0.233 | – | 0.765 |
| global | 5 | -0.015 | -0.025 | -0.005 | 0.010 | 0.032 | 0.128 | – | 0.700 |

Reference model: stimulus-locked regressors and population-average calcium. ΔR² = R²(combined) − R²(reference). p from 1,000 within-type trial-swap permutations (stimulated windows exchanged only with stimulated, unstimulated only with unstimulated), with the full leave-one-trial-out procedure repeated for each permutation. q (primary) is the Benjamini–Hochberg correction across the five mice for the prespecified activated barrel-cortex target; q (115 tests) correct across all combinations. SSpbfd_contra/ipsi are the atlas-defined barrel-field regions, independent of the activation map.

**Supplementary Table 6.**

*Selection strategies versus random selection, held-out-trial framework (family F3, 20 tests)*

| **Comparison** | **Neurons** | **Mean ΔR²** | **Mice better** | **p** | **q (BH)** |
| --- | --- | --- | --- | --- | --- |
| forward stepwise vs random (held-out trials) | 10 | -0.071 | 2/5 | 0.436 | 0.705 |
| forward stepwise vs random (held-out trials) | 15 | -0.209 | 2/5 | 0.197 | 0.663 |
| forward stepwise vs random (held-out trials) | 20 | -0.333 | 0/5 | 0.105 | 0.663 |
| forward stepwise vs random (held-out trials) | 30 | -0.143 | 2/5 | 0.269 | 0.663 |
| expected model change vs random (held-out trials) | 10 | -0.058 | 2/5 | 0.469 | 0.705 |
| expected model change vs random (held-out trials) | 15 | -0.121 | 2/5 | 0.332 | 0.663 |
| expected model change vs random (held-out trials) | 20 | -0.169 | 2/5 | 0.202 | 0.663 |
| expected model change vs random (held-out trials) | 30 | -0.094 | 2/5 | 0.207 | 0.663 |
| query by committee vs random (held-out trials) | 10 | -0.008 | 2/5 | 0.817 | 0.851 |
| query by committee vs random (held-out trials) | 15 | -0.011 | 3/5 | 0.845 | 0.851 |
| query by committee vs random (held-out trials) | 20 | -0.022 | 3/5 | 0.494 | 0.705 |
| query by committee vs random (held-out trials) | 30 | -0.018 | 1/5 | 0.292 | 0.663 |
| LASSO order vs random (held-out trials) | 10 | 0.038 | 4/5 | 0.221 | 0.663 |
| LASSO order vs random (held-out trials) | 15 | 0.011 | 3/5 | 0.829 | 0.851 |
| LASSO order vs random (held-out trials) | 20 | -0.058 | 2/5 | 0.403 | 0.705 |
| LASSO order vs random (held-out trials) | 30 | -0.006 | 2/5 | 0.684 | 0.851 |
| elastic-net order vs random (held-out trials) | 10 | 0.077 | 5/5 | 0.017 | 0.344 |
| elastic-net order vs random (held-out trials) | 15 | 0.043 | 3/5 | 0.300 | 0.663 |
| elastic-net order vs random (held-out trials) | 20 | -0.040 | 2/5 | 0.529 | 0.705 |
| elastic-net order vs random (held-out trials) | 30 | 0.003 | 4/5 | 0.851 | 0.851 |

Leave-one-trial-out ridge regression; correction within the family of 20 tests.

**Supplementary Table7.**

*Neurons needed to recover 80%, 90% and 95% of full-population performance on held-out trials (Fig. 4c,d)*

| **Mouse** | **Strategy** | **Full-population R²** | **80% recovery** | **90% recovery** | **95% recovery** |
| --- | --- | --- | --- | --- | --- |
| 3 | EMC | 0.188 | 8 | 12 | 14 |
| 3 | Elastic net | 0.188 | 1 | 1 | 5 |
| 3 | LASSO | 0.188 | 1 | 1 | 5 |
| 3 | QBC | 0.188 | 11 | 15 | 22 |
| 3 | Forward stepwise | 0.188 | 10 | not reached | not reached |
| 3 | Random | 0.188 | 24 | 27 | not reached |
| 5 | EMC | 0.190 | 7 | 14 | 20 |
| 5 | Elastic net | 0.190 | 1 | 1 | 1 |
| 5 | LASSO | 0.190 | 1 | 1 | 1 |
| 5 | QBC | 0.190 | 22 | 27 | not reached |
| 5 | Forward stepwise | 0.190 | 25 | 27 | 30 |
| 5 | Random | 0.190 | 25 | 28 | not reached |

Smallest subset size at which the leave-one-trial-out R², averaged over five starting subsets, reached the stated fraction of the all-neuron R² of the same animal (evaluated sizes 5–30 for strategies starting from five neurons; 1–30 for LASSO and elastic net, whose regularization paths start from one neuron).

**Supplementary Table 8.**

*Association between neuronal properties and informativeness (14 properties)*

| **Property** | **Mean Spearman ρ** | **p** | **q (BH)** |
| --- | --- | --- | --- |
| Neuronal–BOLD coupling | 0.275 | 0.010 | 0.135 |
| Distance to nearest neuron | 0.110 | 0.165 | 0.961 |
| Distance from field-of-view centre | 0.081 | 0.287 | 0.961 |
| Spectral entropy | -0.028 | 0.493 | 0.961 |
| Skewness | 0.046 | 0.568 | 0.961 |
| Eigenvector centrality | -0.064 | 0.572 | 0.961 |
| Network strength | -0.055 | 0.630 | 0.961 |
| Stimulus response | 0.041 | 0.659 | 0.961 |
| Synchrony with population | -0.052 | 0.665 | 0.961 |
| Participation coefficient | 0.015 | 0.739 | 0.961 |
| Redundancy (maximum \|r\| with another neuron) | -0.024 | 0.755 | 0.961 |
| Transient amplitude | -0.010 | 0.909 | 0.989 |
| Within-module degree z-score | -0.005 | 0.968 | 0.989 |
| Transient rate | 0.002 | 0.989 | 0.989 |

Spearman correlation between each property and neuronal informativeness within each mouse; p from a one-sample t-test of the five per-mouse correlations against zero; correction across the 14 properties.

**Supplementary Table 9.**

*Held-out-trial R² for population-level and coupling-defined neuronal sets, activated barrel cortex (Fig. 5a,b)*

| **Neuronal set** | **Mouse 1** | **Mouse 2** | **Mouse 3** | **Mouse 4** | **Mouse 5** |
| --- | --- | --- | --- | --- | --- |
| Population average | -0.056 | -0.123 | -0.033 | 0.004 | -0.067 |
| 10 least-connected neurons | -0.018 | -0.016 | 0.047 | -0.201 | -0.057 |
| 10 hub neurons | 0.002 | -0.046 | 0.132 | -0.065 | 0.142 |
| 10 random neurons (mean of 20 draws) | -0.002 | -0.014 | 0.149 | -0.070 | 0.125 |
| 5 PCA components | -0.008 | 0.027 | -0.018 | -0.091 | 0.050 |
| 5 ICA components | 0.005 | 0.022 | -0.018 | -0.069 | 0.048 |
| 5 NMF components | 0.039 | 0.043 | 0.082 | -0.061 | 0.050 |
| 10 PCA components | 0.021 | -0.017 | 0.136 | -0.078 | 0.131 |
| 10 ICA components | 0.021 | 0.003 | 0.153 | -0.062 | 0.129 |
| 10 NMF components | 0.055 | 0.005 | 0.165 | -0.090 | 0.124 |
| 5 positively coupled | 0.048 | 0.007 | 0.126 | -0.277 | 0.163 |
| 5 negatively coupled | -0.021 | 0.001 | 0.142 | 0.035 | -0.056 |
| 10 positively coupled | -0.031 | -0.038 | 0.140 | -0.258 | 0.096 |
| 10 negatively coupled | 0.015 | -0.017 | 0.115 | 0.095 | -0.026 |
| 5 positive + 5 negative | 0.093 | 0.005 | 0.200 | -0.169 | 0.102 |
| All neurons | -0.001 | -0.031 | 0.188 | -0.092 | 0.190 |

Components (PCA, ICA, NMF), correlation networks (hubs, least-connected) and coupling signs were estimated from training trials only within each leave-one-trial-out fold.

**Supplementary Table 10.**

*Effect of the BOLD interpolation method on all-neuron predictive performance (activated barrel cortex, time-point-based framework)*

| **Interpolation of BOLD onto calcium timestamps** | **Mouse 1** | **Mouse 2** | **Mouse 3** | **Mouse 4** | **Mouse 5** |
| --- | --- | --- | --- | --- | --- |
| Linear | 0.061 | 0.422 | 0.629 | 0.385 | 0.234 |
| Nearest neighbour | 0.038 | 0.362 | 0.601 | 0.335 | 0.184 |
| Quadratic | 0.045 | 0.398 | 0.628 | 0.357 | 0.213 |
| Cubic spline | 0.046 | 0.398 | 0.628 | 0.354 | 0.212 |
| PCHIP | 0.051 | 0.408 | 0.628 | 0.367 | 0.222 |
| Smoothing spline | 0.211 | 0.454 | 0.555 | 0.460 | 0.320 |

Cross-validated R² with all recorded neurons (linear SVR, identical tenfold partitions). Linear, nearest-neighbour, quadratic, cubic-spline and PCHIP interpolation pass through every measured BOLD value; among these, linear interpolation gave the highest R² in every mouse. The smoothing spline does not pass through the measured values and therefore changes the prediction target; it gave higher R² in four mice and lower R² in mouse 3. Linear interpolation was retained, as in the original study.

**Supplementary Figures**

**Supplementary Figure 1.**

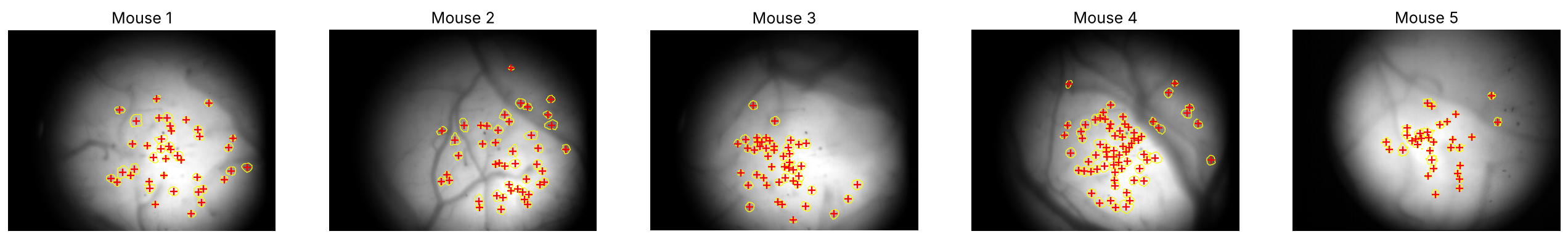

**Supplementary Figure 1.** Verification of neuron positions. Average field-of-view image of each mouse, taken unaltered from the dataset of Ubaghs et al.¹, with every neuron’s footprint outlined (yellow) and the neuron centroid used in Fig. 1e marked (red cross). Footprints, centroids and images share one pixel grid. Every centroid lies within its own footprint (median distance from the footprint peak, 1.7–2.6 pixels). Neuronal footprints are overlaid on each mouse’s average field-of-view image obtained from the original dataset published by Ubaghs et al.¹.
